# Monomeric Aβ40 and Aβ42 share similar solvation profiles but differ subtly in C-terminal structural propensity

**DOI:** 10.64898/2026.12.11.771738

**Authors:** Kirsten M. Silvey, Ali Raza, Thomas Löhr, Carlo Camilloni, Massimiliano Bonomi, Michele Vendruscolo, D. Flemming Hansen, Gabriella T. Heller

## Abstract

Amyloid-β (Aβ) peptides are intrinsically disordered fragments of the amyloid precursor protein (APP) and are implicated in the pathology of Alzheimer’s disease. The two major isoforms, Aβ40 and Aβ42, differ by only two amino acid residues at the C-terminus, yet Aβ42 aggregates more readily and is more closely associated with disease progression. Whether the higher aggregation propensity of Aβ42 reflects altered properties of the monomeric ensemble, including its hydration and transient structure, remains unresolved. Here, we investigated solvent accessibility and conformational preferences in the first 40 residues of Aβ40 and Aβ42 using a combination of NMR spectroscopy and molecular dynamics (MD) simulations. Phase-modulated CLEAN chemical exchange (CLEANEX-PM) experiments yielded an Aβ42/Aβ40 ratio of apparent magnetization-transfer rates of 0.99 (95% CI 0.75–1.54) over 15 sites in residues 1–31 and 0.79 (95% CI 0.55– 1.23) over six sites in residues 32–39. The isoform ratio was 20% lower in the C-terminal region than in residues 1–31 (ratio of window means 0.80, 95% CI 0.66–0.91). CLEANEX-PM rates are sensitive to amide hydrogen exchange, hydration and local backbone dynamics, and we therefore interpret them as an integrated, residue-resolved reporter rather than as a direct, site-specific measure of hydrogen exchange. Solvent paramagnetic relaxation enhancement (sPRE) measurements detected no isoform-specific differences, including in the C-terminal region. All-atom metadynamics simulations indicated broadly similar global solvation and conformational properties, with a modestly greater propensity for C-terminal β-structure in Aβ42. Together, these results point against a global reorganization of monomer solvation across the shared sequence as the origin of the faster aggregation of Aβ42. The C-terminal difference in magnetization transfer coincides with the region where simulations indicate a greater propensity for transient β-structure in Aβ42 than in Aβ40.

## Introduction

Amyloid-β peptides (Aβ) are generated by proteolytic cleavage of the amyloid precursor protein (APP).^1–3^ They are central to the pathology of Alzheimer’s disease, where their aggregation into oligomers and fibrils is closely linked to neurodegeneration.^1^ The two most abundant isoforms, Aβ40 and Aβ42, differ only by two C-terminal residues, yet Aβ42 exhibits a markedly higher aggregation propensity and stronger correlation with disease progression.^4^ Understanding whether this distinction originates from differences in the monomeric ensembles of Aβ40 and Aβ42, rather than from intermolecular effects, remains a long-standing question, and whether differential solvation of Aβ40 and Aβ42 contributes to their divergent aggregation kinetics remains unresolved.

Nuclear magnetic resonance (NMR) spectroscopy and computational studies have thus far indicated that both isoforms lack stable secondary or tertiary structure in solution, behaving as highly dynamic conformational ensembles.^2,5–9^ Chemical shifts for the first ∼35 residues of Aβ40 and Aβ42 are essentially indistinguishable,^2^ underscoring their similarity at the monomeric level. Nevertheless, subtle but reproducible differences have been detected at the C-terminus.^3^ ^15^N spin-relaxation measurements suggested increased rigidity at the C-terminus of Aβ42,^10^ and denaturant-dependent NMR experiments revealed a low-population transient β-hairpin involving residues I32–A42 that is largely absent in Aβ40.^3^ These experiments are consistent with recent all-atom simulation work reporting isoform-specific differences concentrated in the C-terminal region of Aβ42.^9^ These observations support the idea that rare and low-populated conformers in Aβ42 may act as nucleation-competent states, providing a potential structural basis for its faster aggregation despite overall disorder. They also indicate that any isoform difference in a solvent-exchange observable could in principle arise from altered local flexibility rather than from altered hydration.

In addition to rare β-structure formation in the monomer, thermodynamic studies suggest that Aβ aggregation can be substantially entropy-driven.^11,12^ Aggregation can be favored by solvent-mediated contributions, including the release of hydration water from hydrophobic surfaces, which may partly compensate for the loss of conformational entropy.^13^ The two-residue extension at the C-terminus of Aβ42 increases hydrophobicity and may enhance such solvent-mediated contributions, thereby potentially contributing to the lower apparent barrier for early aggregation events. Whether differences in solvent accessibility are evident and detectable at the residue level of the monomer, and whether these might contribute to the distinct aggregation behaviors of Aβ40 and Aβ42, remains unresolved.

Here, we compare the residue-level solvation profiles of monomeric Aβ40 and Aβ42 using complementary NMR and computational approaches. Phase-modulated CLEAN chemical exchange (CLEANEX-PM) experiments^14,15^ were used to measure water-to-amide magnetization transfer across the sequence. In a folded protein, such measurements are interpreted within the Linderstrøm–Lang framework^16,17^ as reporting on amide hydrogen exchange from transiently solvent-exposed states. In a peptide as disordered as Aβ, where backbone amides are already substantially exposed and fluctuate rapidly, the observed buildup instead reflects a combination of solvent exchange chemistry, hydration, and local backbone flexibility, and we treat these profiles as an integrated, residue-resolved reporter of solvent interaction rather than as site-specific exchange rates. Amide hydrogen exchange is steeply pH-dependent, so small differences in solution conditions between samples can dominate genuine isoform differences. In addition, the low peptide concentrations required to preserve the monomeric state limit sensitivity and necessitate long acquisitions, over which progressive monomer depletion, which is more severe for the faster-aggregating Aβ42, can mimic reduced solvent exchange. To the best of our knowledge, no study has systematically addressed these challenges in the context of Aβ40 and Aβ42’s divergent aggregation kinetics. To make the isoform comparison robust, we quantified monomer depletion over the course of each experiment, implemented a pseudo-3D acquisition scheme that distributes aggregation-dependent signal loss across all mixing times, and included free ¹³C-labeled histidine as an internal reporter of sample integrity and solution pH. Solvent paramagnetic relaxation enhancement (sPRE) provided an orthogonal measure of surface exposure, and all-atom metadynamics simulations were used to assess ensemble properties, residue-level accessibility, and the population of transient structural features. Together, these approaches test whether the two isoforms differ detectably in residue-level solvent accessibility within the monomeric ensemble.

## Results and Discussion

### A ¹³C-edited histidine reference enables sample screening before multi-day acquisitions

Aβ samples were prepared with 20 µM free ¹³C-labeled histidine, included initially as a coarse, bulk-solution pH reference.^18^ Because the peptides are ¹⁵N- but not ¹³C-labeled, a ¹³C-edited 1D spectrum returns the histidine resonances alone, sharp and free of protein background, and can be recorded in a few minutes at the concentrations used here. The two imidazole ¹H resonances shift systematically with pH, and their separation defines a titration curve (Figure S1a,b, fitted pKa= 6.40 ± 0.02), which is insensitive to absolute referencing. We noticed in the course of this work that the same experiment also reported on sample integrity: preparations that had begun to aggregate during handling were identifiable by disappearance of the histidine peaks, well before comparable changes could be quantified in the ^15^N-^1^H HSQC spectrum of the dilute peptide. We did not establish the origin of the intensity loss, and we used it only as an empirical indicator. Preparations failing this screen were discarded rather than committed to a multi-day CLEANEX acquisition, and the same histidine ^13^C 1D experiment was re-recorded at the end of the experiment as a final quality control. The imidazole resonance chemical shift positions were constant between Aβ40 and Aβ42 preparations and sharp peaks were visible before and after the CLEANEX acquisition in every preparation retained for analysis (Figure S1c). Quantitatively, the histidine’s ability to report pH is limited at the pH ranges used herein: by pH 8.5 the imidazole titration curve has largely flattened, so identical chemical shift differences between two samples constrain ΔpH only to approximately ±0.2 units (Figure S1b). To ensure a finer pH match, the concentrated stocks were matched to within 0.03 pH units of pH 8.50 on ice using a microtip pH meter before dilution, with the histidine shift providing the ±0.2-unit check on the diluted samples.

### Monomer signal depletes more extensively in Aβ42 than in Aβ40, uniformly along the sequence

A full CLEANEX-PM series at the low peptide concentrations used to preserve the monomeric state requires up to three days per sample, over which aggregation progressively removes monomer from the observable pool. To quantify this directly, we recorded a reference ^15^N-^1^H HSQC both immediately before and immediately after the CLEANEX experiment in three independent preparations of each isoform and computed the per-residue change in intensity between them (Figure 1a, b). Residues quantifiable in fewer than three preparations were excluded, leaving 26 residues for Aβ40 and 24 for Aβ42.

**Figure 1.**
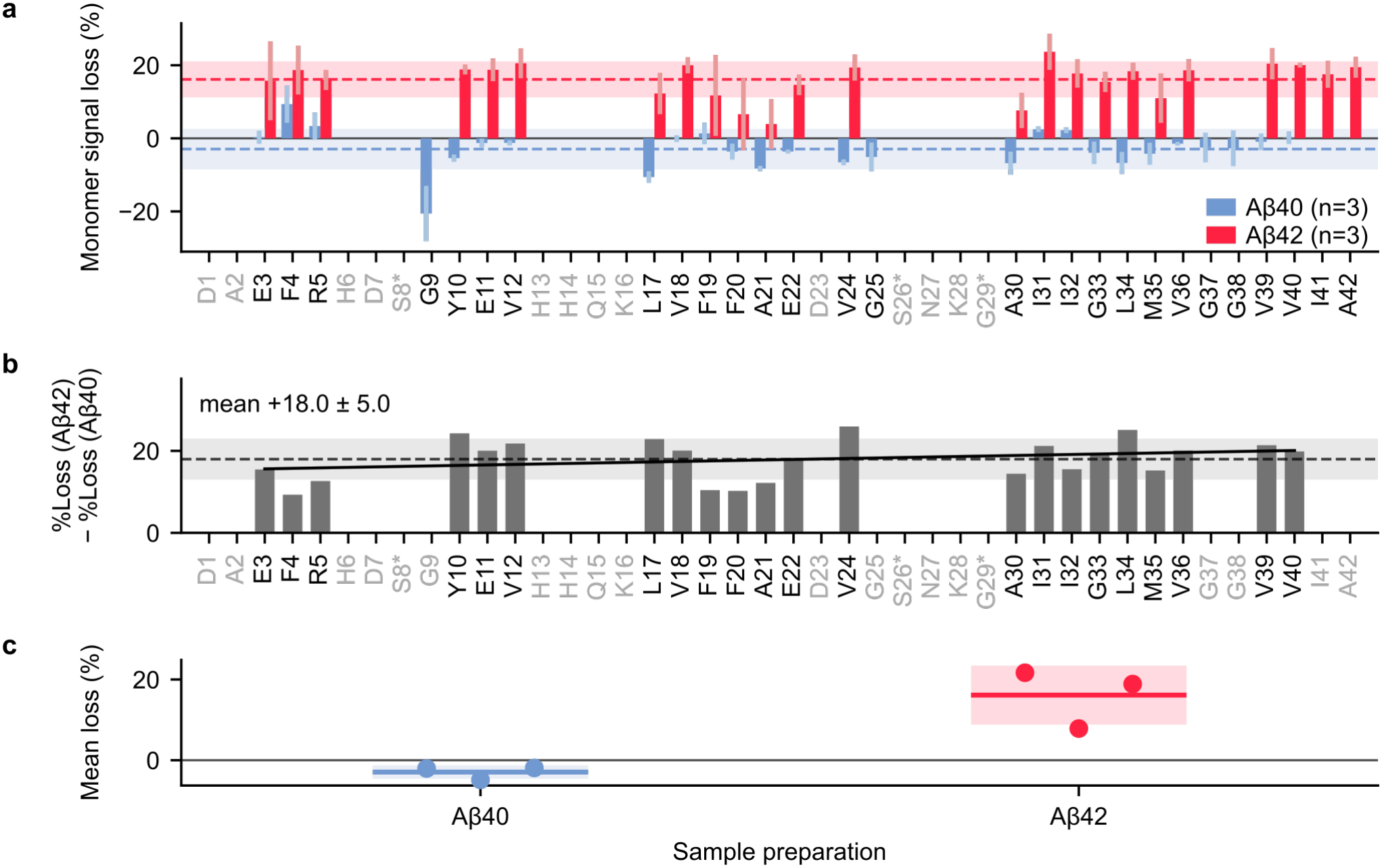
Monomer signal depletes more extensively in Aβ42 than in Aβ40 during CLEANEX acquisition, uniformly along the sequence. Depletion was quantified from reference F-HSQC spectra recorded immediately before (ref1) and immediately after (ref2) the pseudo-3D CLEANEX cube, as 100(1 − *I*_ref2_/*I*_ref1_) for each backbone amide. Positive values denote loss of monomer signal across the acquisition and negative values denote an apparent gain. All spectra were recorded on 20 µM ^15^N-labeled peptide at pH 8.5 and 278 K, from three independent preparations of each isoform. Residues quantifiable in fewer than three preparations were excluded, leaving 26 residues for Aβ40 and 24 for Aβ42. **(a)** Per-residue monomer signal loss for Aβ40 (blue) and Aβ42 (red). Bars are means across the three preparations, with error bars showing the SEM across preparations. Dashed lines mark the sequence-averaged loss for each isoform (Aβ40, −2.9%; Aβ42, +16.1%) and shaded bands ± 1 SD of the residue-to-residue variation about the means. Residue labels in grey denote residues for which no value is plotted; those quantified in fewer than three preparations are marked with an asterisk. **(b)** Per-residue difference in monomer signal loss between isoforms. The dashed line and shaded band show the mean ± 1 SD across residues (+18.0 ± 5.0%); the solid line is a linear fit against residue number, showing no strong trend with sequence position. **(c)** Sequence-averaged loss for each individual preparation (points), with the isoform mean (horizontal line) and ± 1 SD across preparations (shaded band): Aβ40, −2.9 ± 1.7%; Aβ42, +16.1 ± 7.3%.

For Aβ40, intensities were essentially unchanged across the timescale of the acquisition, with a small apparent gain (−3 ± 2%, mean ± SD across three preparations). Because Aβ40 aggregates slowly under these conditions, we attribute this small offset to isoform-independent experimental factors (e.g., shim) rather than to peptide behavior. Aβ42, in contrast, lost 16 ± 7% of its monomer signal over the same interval. The between-preparation spread for Aβ42 signal loss was substantial (8– 22%), consistent with the known stochasticity of Aβ42 nucleation^4^ (Figure 1c). Aβ42 loss exceeded Aβ40 loss at all 22 residues quantifiable in both isoforms (Figure 1b).

Per-residue values scattered about the sequence mean by 5.5% (Aβ40) and 4.9% (Aβ42) (shaded bands, Figure 1a), with no systematic trend along the sequence. The isoform difference (Aβ42 loss minus Aβ40 loss at each residue) was 18 ± 5% (mean ± SD) across 22 residues, with no trend across the sequence (p = 0.20) and no difference between the N- and C-terminal halves (p = 0.30; Figure 1b). A slight increase toward the C-terminus is apparent but not significant. Because the depletion is uniform along the sequence, it acts as a common scalar across residues within a preparation and therefore cannot generate residue-dependent differences between the isoforms. Its magnitude, however, is large enough to affect how the CLEANEX experiments must be acquired and normalized.

### Adapting CLEANEX-PM to a disordered, aggregating sample

Given prior evidence for transient C-terminal β-structure in Aβ42,^3,10^ we asked whether such low-population conformers might lead to detectable differences in residue-level CLEANEX-PM profiles in the monomeric state. CLEANEX-PM reports on the rate of magnetization transfer from bulk water to backbone amide protons. The phase-modulated spin lock is designed to cancel cross-relaxation by exploiting the opposite signs of the NOE and ROE, and the pulse sequence is a benchmark method for folded proteins.^14,15^ The compensation scheme was not designed for unfolded or disordered proteins, such as Aβ, however, and proton-detected saturation-transfer measurements in such systems are additionally complicated by multiple magnetization-transfer pathways within the proton pool, including exchange-relayed transfer through rapidly exchanging side-chain protons.^19^ We therefore report apparent exchange rates, *k*_app_, defined as the total rate of magnetization transfer from water to the amide, which comprises proton exchange together with any residual dipolar cross-relaxation and exchange-relayed contributions. Some of these pathways reflect solvent exposure at the amide itself; others do not. Exchange-relayed transfer through a side-chain hydroxyl reports on solvent access at that hydroxyl, and residual intramolecular cross-relaxation, principally from Hα, reports on backbone geometry rather than hydration. Rather than attempt to separate these contributions, we treat *k*_app_ as an integrated, residue-resolved reporter of the local environment of each amide, sensitive to hydration, backbone geometry and side-chain dynamics together. Forward models relating hydrogen exchange to conformational ensembles are developing rapidly, including for disordered proteins,^20^ but the contributions to *k*_app_ are not separable here, and we therefore do not convert *k*_app_ to protection factors.

Within the Linderstrøm–Lang framework,^16,17^ chemical exchange requires transient access to an exchange-competent state, so an observed rate reflects both the intrinsic rate and the population of solvent-exposed conformations. For a disordered peptide, where amides are substantially exposed and structural fluctuations are fast, the measurement reports on ensemble-averaged accessibility. It cannot resolve individual rare conformers, but it can test whether such states are sufficiently populated and sufficiently protected from the solvent to shift the ensemble average.

CLEANEX-PM experiments were performed at low peptide concentrations (∼20 µM), 5 °C, and pH 8.5, conditions chosen to maximize signal from the monomeric state and delay aggregation. With reported dimer dissociation constants of 16 mM (Aβ42) and 53 mM (Aβ40),^21^ fewer than 0.3% of molecules are predicted to be dimeric at this concentration. Recording five mixing delays per sample (described below) takes up to three days per sample, over which Aβ42 loses substantially more monomer signal than Aβ40 (Figure 1).

The intensity measured at a given mixing delay therefore reflects not only hydrogen exchange, hydration, and local backbone flexibility, but also how much monomer remained visible when that delay was recorded. In a conventional 2D series, the mixing delays are acquired sequentially, so for an aggregating sample like Aβ, mixing delays recorded later in the series would be attenuated relative to those recorded earlier, for reasons unrelated to magnetization transfer. This would alter the shape of the buildup curve rather than simply reducing its amplitude, and the exchange rate extracted from it would be correspondingly biased.

We addressed this in two ways. First, CLEANEX data were collected from five independent preparations of each isoform, with multiple replicates acquired at each mixing time. The order of exchange delays (*τ*_m_) was randomized across replicates to distribute aggregation-dependent intensity loss and enable averaging across independent datasets. Second, we implemented a pseudo-3D CLEANEX experiment (Figure S2) in which a full set of *τ*_m_ mixing delays is collected before incrementing the indirect ^15^N dimension. This scheme averages aggregation effects across mixing delays within a single dataset on a timescale of minutes, thereby minimizing bias in the extracted exchange buildup curves caused by progressive signal attenuation. Within this timeframe, every mixing delay samples the same average monomer concentration, and as a result depletion scales the buildup curve by a common factor and leaves its shape intact. Aggregation on the longer timescale (days) manifests primarily as line broadening along the ^15^N dimension.

### Apparent exchange rates are similar between isoforms, with a modest reduction in the C-terminal region of Aβ42

Aβ40 and Aβ42 share identical sequences through residue 40, and sequence-based predictions of intrinsic amide exchange depend only on neighboring residues. Intrinsic rates calculated with SPHERE^22–24^ under the experimental conditions (H₂O, pH 8.5, 5 °C) are accordingly identical at every amide from residue 2 to residue 39 (Figure S3). In the case of Aβ40, V40’s amide is C-terminal, whereas it is internal in Aβ42. Consequently, its predicted rate differs substantially between the isoforms. V40 is therefore excluded from the CLEANEX comparisons below, as are I41 and A42, which have no Aβ40 counterpart. Any difference we observe must therefore arise from structure and/or dynamics, which act at specific positions, or from a mismatch in sample conditions (e.g., pH, temperature, peptide concentration, spectral referencing, monomer depletion), which does not.

CLEANEX intensities were normalized to the time-averaged reference 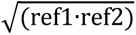 where a post-acquisition reference (ref2) was available (three of five preparations per isoform), and to the pre-acquisition reference (ref1) otherwise. Because monomer depletion is uniform along the sequence (Figure 1), this normalization effectively acts as a per-preparation scalar. Uncertainties throughout were obtained by a bootstraping analysis that resamples preparations.

Apparent exchange rates were obtained for 25 residues in Aβ40 and 23 in Aβ42 (Figure 2a,b), of which 21 are quantifiable in both isoforms and are compared directly (Figure 2c). We first examined residues 1–31, the region lying outside the β-hairpin register (I32–A42) reported previously for Aβ42.^3^ The four residues quantifiable only in Aβ40 (G9, G25, G37 and G38) are all glycines, whose rapid exchange yields weak CLEANEX cross-peaks that fall below detection in the faster-aggregating Aβ42 samples. Over the 15 residues quantifiable in the range from residues 1–31, the geometric mean ratio *k*_app_(Aβ42)/*k*_app_(Aβ40) is 0.99 (95% CI 0.75–1.54): no isoform difference is resolved. The six residues at and beyond position 32 (I32, G33, L34, M35, V36, V39) are consistently lower (p = 0.02 by permutation across residues), with a mean ratio of 0.79 (95% CI 0.55–1.23) and a step relative to residues 1–31 of 0.80 (the ratio of the two window means; 95% CI 0.66–0.91). This step is unchanged by leaving out any single preparation of either isoform (range 0.73–0.83 across ten leave-one-out estimates). The step is likewise unchanged by the choice of normalization. Normalizing every preparation to the pre-acquisition reference alone, or restricting the analysis to the three preparations per isoform with both references (see Methods), gives steps of 0.78 and 0.75, compared to 0.80 for the mixed normalization described above. The residues 1–31 baseline is more sensitive to this normalization, ranging from 0.78 to 0.99 across the same three schemes (Figure S4a-c). The ranges of individual residue ratios overlap almost entirely (0.64–1.30 for residues 1–31, 0.59–1.02 for residues 32–39). Three residues in the 1–31 window fall below the C-terminal mean and V39 shows essentially no difference (1.02).

**Figure 2.**
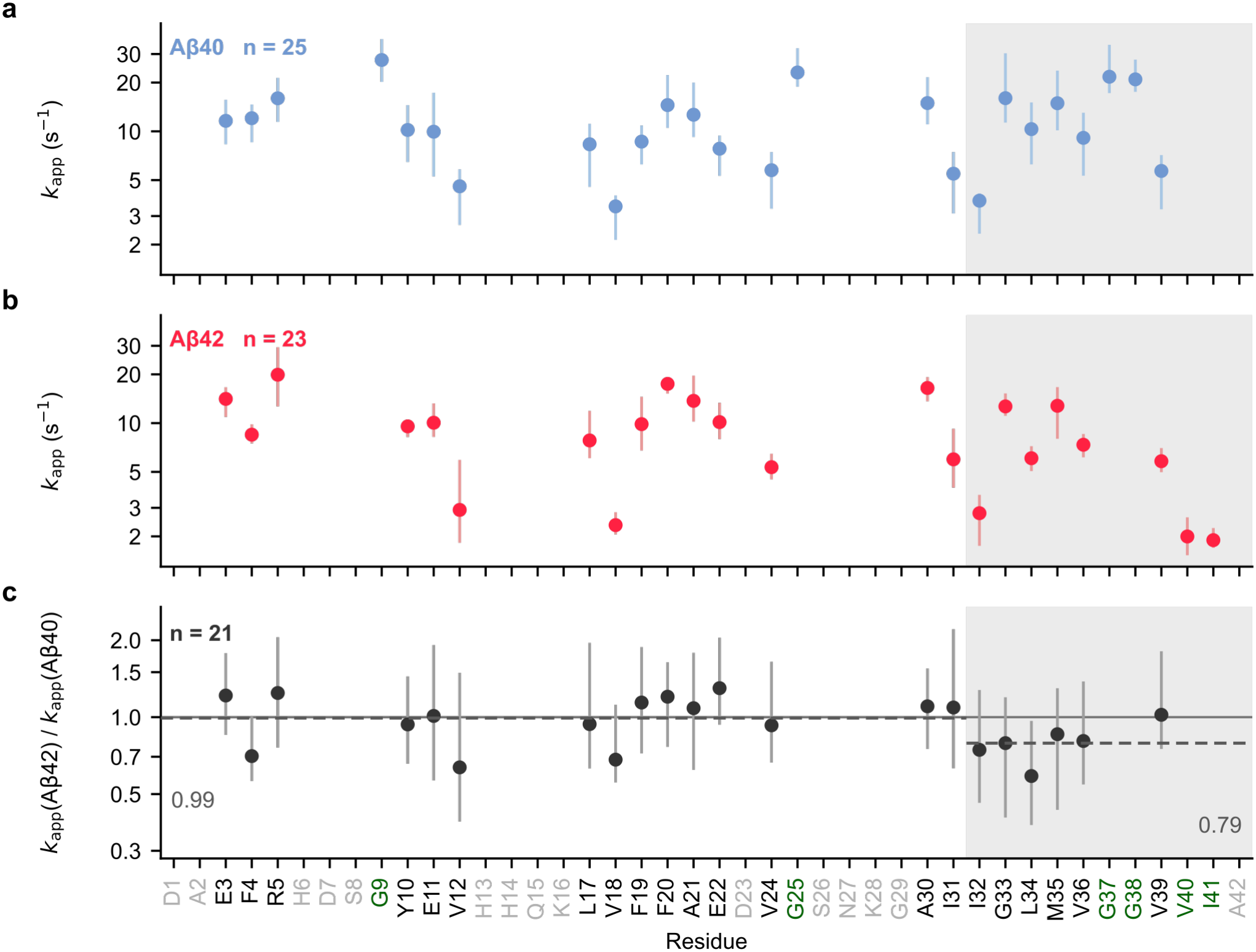
Apparent exchange rates are similar between the isoforms, with a modest reduction in the C-terminal region of Aβ42. Apparent exchange rates, *k*_app_ for **(a)** Aβ40 and **(b)** Aβ42, and **(c)** their ratio, *k*_app_(Aβ42)/*k*_app_(Aβ40). Rates were obtained from five independent preparations of each isoform, with intensities normalized to the time-averaged reference 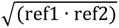 where a post-acquisition reference (ref2) was available and to the pre-acquisition reference otherwise (ref1). Panels (a) and (b) show every residue with a usable fit (25 and 23 respectively) and share a logarithmic rate axis; the four residues quantifiable only in Aβ40 (G9, G25, G37 and G38) are all glycines. Panel (c) shows the 21 residues quantified in both isoforms, with dashed lines marking the geometric means over residues 1–31 (0.99) and over residues 32 and beyond (0.79). Error bars are 95% confidence intervals from a bootstrap resampling preparations (1,000 replicates); the axis is logarithmic. Shading marks residues 32–42, the β-hairpin register reported for Aβ42.^3^ V40 and I41 are quantified in Aβ42 and appear in (b), but are excluded from (c): V40 because its amide is C-terminal in Aβ40 but internal in Aβ42, so sequence alone predicts a large isoform difference (**Figure S3**), and I41 because it has no Aβ40 counterpart. A42 did not give a usable fit.

We also note that coverage of the C-terminal region is incomplete. G37 and G38 could not be quantified in Aβ42, so the turn of the proposed hairpin is not sampled and I41 and A42 are excluded for the reasons above.

Across the residues that can be quantified under these conditions, Aβ40 and Aβ42 show similar apparent exchange rates (Figures S5-7): over residues 1–31 the isoforms are highly similar within error of the measurement. A modest reduction is observed in the C-terminal region of Aβ42. This difference persists despite sample-to-sample variation and the choice of reference normalization method. This region coincides with the β-hairpin register reported previously for Aβ42,^3^ which we examine by simulation below. Whatever its origin, the effect is modest: the Aβ42/Aβ40 ratio of ensemble-averaged magnetization transfer is about 20% lower in this region than in residues 1–31.

### Solvent PRE experiments reveal no major isoform-specific differences

To test whether the C-terminal reduction reflects a difference in solvent accessibility, we carried out solvent paramagnetic relaxation enhancement (sPRE) experiments using gadodiamide as a freely diffusing paramagnetic agent. Because protein samples were prepared at low concentrations (∼20 µM) to minimize aggregation, relaxation-based approaches relying on *R*_2_ measurements were not feasible due to insufficient sensitivity. Instead, we monitored direct peak intensity loss as a function of gadodiamide concentration, which provides a semiquantitative measure of relative solvent exposure.

Both Aβ40 and Aβ42 exhibited the expected concentration-dependent decrease in peak intensities upon titration of gadodiamide (Figure 3a, b). The magnitude of intensity reduction varied across the sequence, consistent with differences in local solvent accessibility.

**Figure 3.**
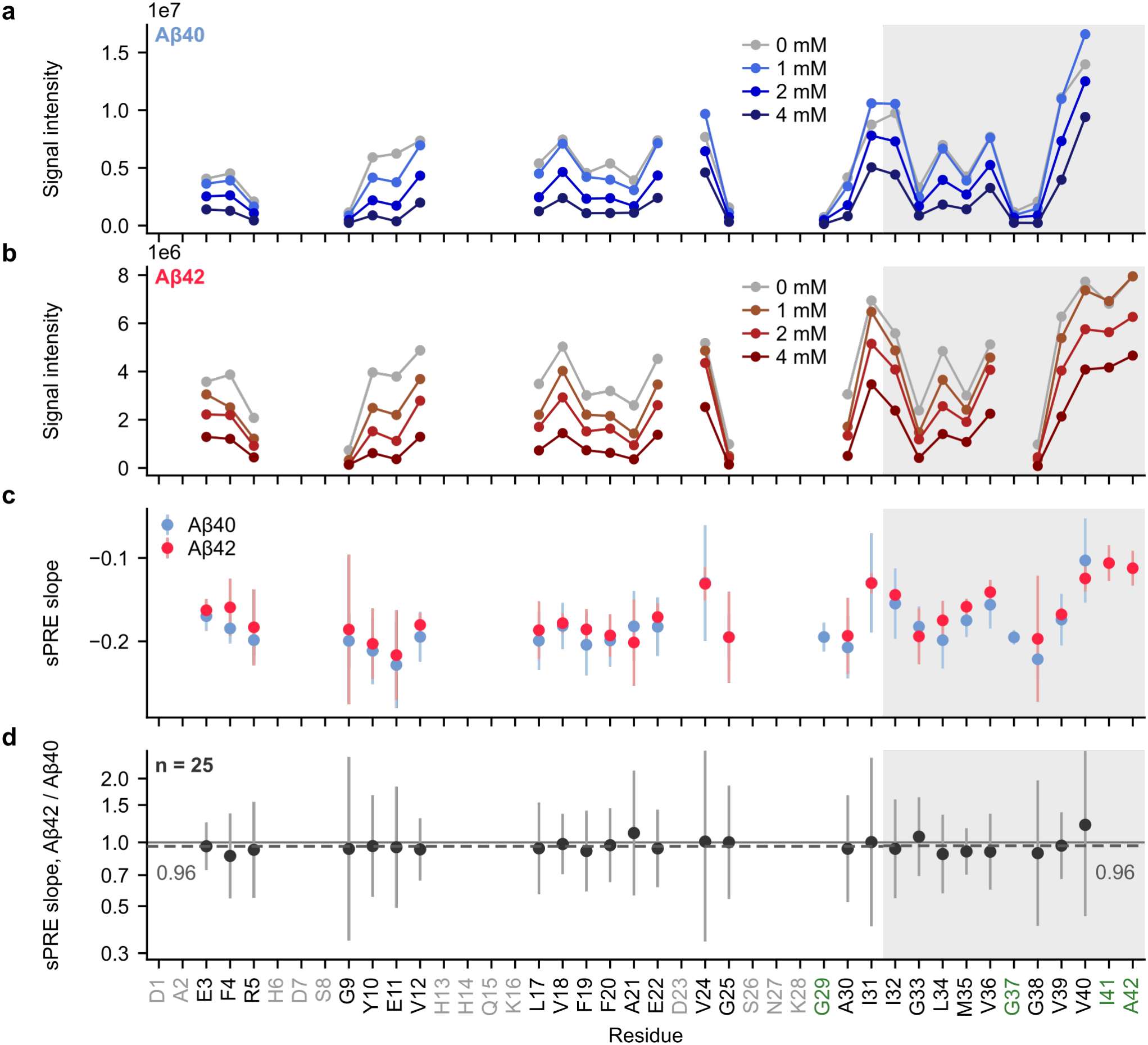
Solvent PRE analysis of Aβ40 and Aβ42. Solvent PRE experiments were performed by titrating gadodiamide into samples of Aβ40 **(a)** and Aβ42 **(b)** at pH 8.5 and 5 °C. Peak intensities decreased with increasing gadodiamide concentration in both isoforms, reflecting expected PRE-induced line broadening due to solvent exposure. **(c)** Slopes of intensity loss with increasing gadodiamide concentration (sPRE values) are plotted for each residue; error bars are standard errors on the fitted slopes. **(d)** Ratio of the sPRE slope magnitudes between isoforms, |Aβ42|/|Aβ40|. Dashed lines are geometric means over residues 1–31 (0.96) and over residues 32 and beyond (0.96); shading marks residues 32–42, the β-hairpin register reported for Aβ42.^3^ Residues in grey are not quantified, green residues are quantified in only one isoform. Within error, the profiles of Aβ40 (blue) and Aβ42 (red) were indistinguishable, indicating no systematic isoform-specific differences in solvent accessibility.

Quantifying the slope of intensity loss for each residue (Figure 3c), the sPRE profiles of Aβ40 and Aβ42 were indistinguishable across the sequence. Applying the same window boundary used for the CLEANEX data (Figure 3d), the ratio of sPRE slopes is 0.957 over residues 1–31 and 0.963 over residues 32 and beyond, giving a step of 1.01 (95% CI 0.93–1.09), where 1.00 denotes no difference between windows. The 95% confidence interval reflects scatter across residues, not between preparations, so it is not directly comparable with the CLEANEX bounds above, which derive from five independent preparations per isoform. Relative to the CLEANEX comparison, the sPRE upper window additionally contains G38, which was not quantifiable in Aβ42, and V40, which was excluded from the CLEANEX measurements because its predicted intrinsic exchange rate differs between isoforms, a consideration specific to amide exchange. Within this context, the sPRE profiles give no indication of an isoform difference at any position, including the C-terminal region.

Taken together, these data suggest that both Aβ40 and Aβ42 are similarly solvent exposed in their monomeric states. The two mechanistically distinct NMR experiments agree across the shared sequence: sPRE experiments do not resolve isoform-specific differences at any residue, and CLEANEX does not resolve any differences outside the C-terminal region, which corresponds to a previously reported β-sheet.^3^ Neither experiment is highly sensitive at the low protein concentrations used herein to preserve the monomeric state. Within these limits, the two measurements argue against isoform-specific differences in monomer solvation.

### Simulations reveal overall similarity with subtle residue-specific differences

We performed all-atom, explicit solvent metadynamics simulations^25,26^ to serve three purposes: (i) to extend the analysis of solvation to residues and regions not accessible experimentally, (ii) to test for systematic isoform-specific differences across the full Aβ sequence, and (iii) to assess whether the experimentally observed C-terminal β-structure propensity of Aβ42^3^ is reproduced within the ensemble. Because CLEANEX and sPRE experiments report on ensemble-averaged solvent accessibility and exchange kinetics, their sensitivity to minor conformational substates is limited. In particular, an ensemble-averaged observable shifts in proportion to both the population of a state and the protection it confers, so a rare conformer may leave no detectable trace in the experimental observable unless it is both sufficiently populated and sufficiently protected. Simulations therefore provide a complementary view of local solvation and transient structure, including features whose populations may be below the detection limit of the NMR measurements.

We have previously reported that the CHARMM22* force field^27^ with the corresponding TIP3P water model^28^ can accurately capture experimental observables for Aβ42,^7,8,29^ and we therefore adopted this framework here. In addition, we have shown that metadynamics enables efficient sampling of the Aβ42 conformational ensemble.^7^ Accordingly, identical simulation protocols and collective variables were applied to both isoforms, with comparable sampling times (∼31 µs replica-accumulated for each; see Methods, SI and Figure S8a,b).

Simulations of monomeric Aβ40 and Aβ42 showed overall similarity in solvation and conformational behavior, with only modest residue-specific differences. Consistent with NMR-accessible observables, residue-resolved solvent-accessible surface areas of backbone amide NH atoms were highly similar across the sequence (Figure 4a), and both Lennard-Jones and Coulombic inter-residue contact maps showed extensive similarity between the two isoforms (Figure 4b,c). Global conformational dimensions, as assessed by the radius of gyration distributions, normalized by peptide length, were nearly indistinguishable for Aβ40 and Aβ42 (Figure 4d). In addition, the distributions of relative hydrophobic and hydrophilic solvent-accessible surface area (SASA), defined as hydrophilic or hydrophobic SASA normalized by the total SASA, overlapped substantially between the two isoforms (Figure 4e,f). Together, these analyses indicate that the monomeric ensembles of Aβ40 and Aβ42 are broadly similar at the level of global solvation, compactness, and inter-residue interactions, consistent with their intrinsically disordered nature.

**Figure 4.**
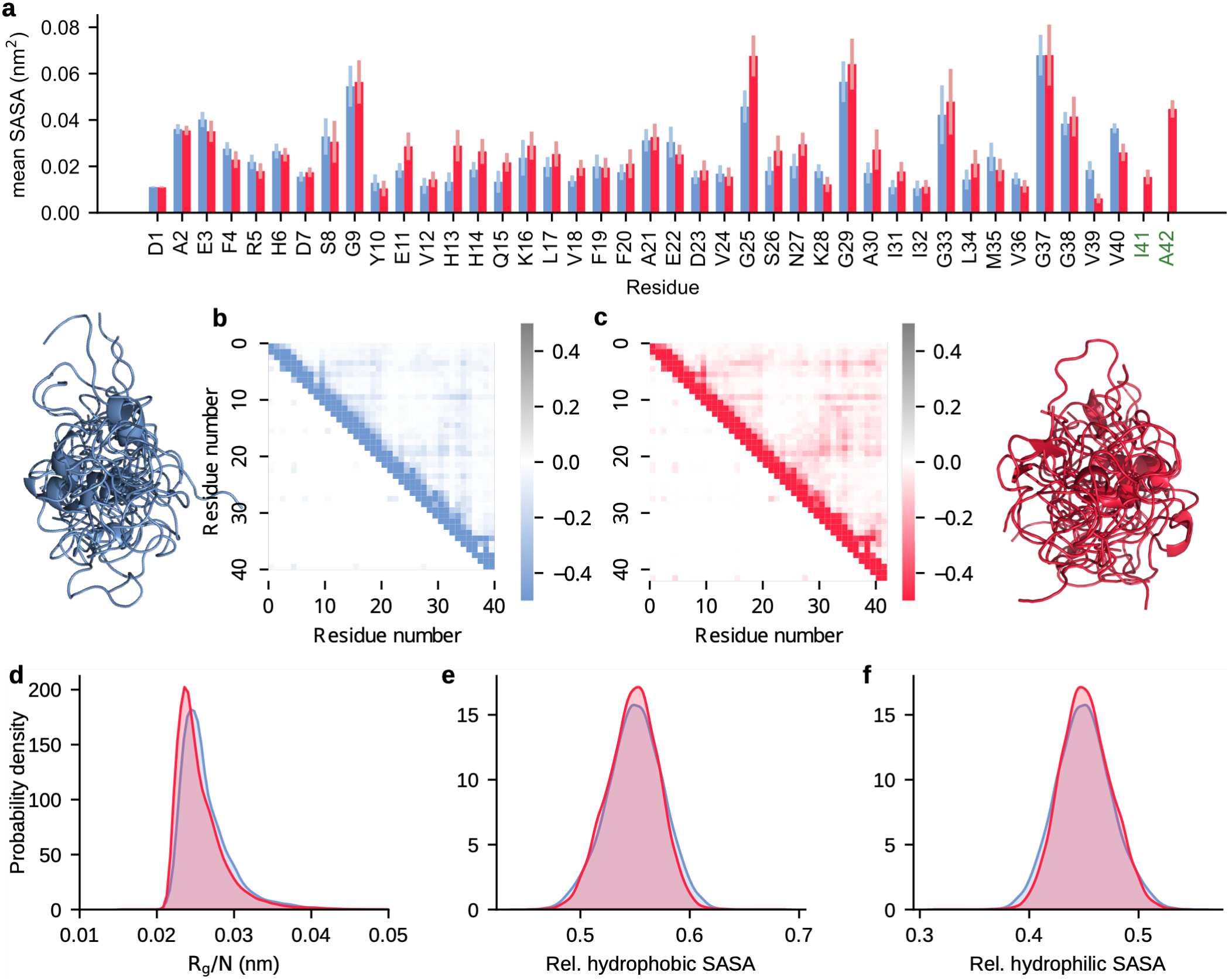
Metadynamics simulations reveal broadly similar solvation and inter-residue interactions in monomeric Aβ40 and Aβ42. **(a)** Solvent-accessible surface area (SASA) of backbone amide NH atoms for Aβ40 and Aβ42, calculated from all-atom metadynamics simulations with explicit-solvent. Error bars represent standard errors from blocking-based analysis (see **SI**). **(b,c)** Weighted inter-residue contact maps for Aβ40 (b) and Aβ42 (c). In each panel, Lennard-Jones contacts occupy the upper-right triangle and Coulombic contacts the lower-left, and the diagonal is set to −1. Each residue pair was classified in every frame as −1, +1 or 0 according to whether its interaction energy fell below the weighted mean minus one standard deviation, above the mean plus one standard deviation, or between the two; these per-frame classifications were then averaged over the reweighted ensemble (see **SI**). Representative conformers to either side are drawn from the Aβ40 (blue) and Aβ42 (red) ensembles. **(d)** Probability distributions of the radius of gyration normalized by the number of residues (N), illustrating extensive overlap between the two isoforms. **(e,f)** Distributions of relative hydrophobic SASA (e) and relative hydrophilic SASA (f) normalized by the total SASA, indicating similar global solvation properties. Simulations were performed using the CHARMM22* force field (see **Methods**), and reported quantities reflect ensemble-averaged behavior of monomeric Aβ.

At the residue level, per-residue backbone amide NH SASA values likewise overlapped extensively between Aβ40 and Aβ42, with only a handful of sites displaying modest deviations (Figure 4a). For example, residues such as H13 and G25 showed slightly higher solvent accessible surface area in Aβ42. Importantly, these differences were small in magnitude, had large blocking errors, and were not systematic across the sequence. The subtle residue-specific differences in mean NH exposure observed for H13 and G25 are below the detection limits of CLEANEX and sPRE measurements, reflecting a combination of the intrinsically fast exchange rates of histidine and glycine amides and limited signal-to-noise. These experimental observables report on ensemble-averaged exchange kinetics and long-range paramagnetic relaxation effects, respectively. The simulations therefore provide complementary insight by resolving small differences in time-averaged local solvation that are not experimentally accessible but may nonetheless influence site-specific exchange behavior.

Taken together, the simulations indicate that monomeric Aβ40 and Aβ42 share similar global solvation and conformational properties, with only minor, distributed residue-level differences in backbone hydration. These differences show no systematic dependence on sequence position and most fall within the per-residue uncertainties of the ensembles (Figure 4a), so they do not amount to an isoform-specific reorganization of the monomeric state that could account for the divergent aggregation propensities.

### Simulations suggest transient β-structure in the C-terminus of Aβ42

While the overall solvation and hydrogen-bonding profiles were highly similar between isoforms, analysis of the secondary structure in the simulations revealed a reproducible difference. Comparison of residue-resolved β-sheet propensity showed that Aβ42 samples enhanced β-structure in the C-terminal region (residues 32–42) relative to Aβ40 (Figure 5a). Both peptides remained predominantly disordered overall; however Aβ42 exhibited a modest tendency to form transient β-sheet structure, whereas comparable β-structure was rarely observed in Aβ40. These β-strands had low occupancy, yet they were consistently observed across independent simulation blocks, suggesting that they represent a reproducible feature of the Aβ42 ensemble with the CHARMM22* force field. We have previously observed similar C-terminal β-sheet formation in independent, unbiased long-timescale simulations of Aβ42.^8^ This C-terminal β-propensity is also independently reproduced in a recent, methodologically distinct simulation study using the CHARMM36m force field and a two-CV (α/β-content) well-tempered metadynamics scheme at 310K, a substantially higher temperature than the 278 K used here, which likewise identified a persistent β-rich segment spanning approximately residues 29–42 in Aβ42 that is absent in Aβ40.^9^ The recurrence of this feature across force fields, enhanced-sampling schemes, and simulation temperatures suggests that C-terminal β-formation is a reproducible, sequence-encoded property of the Aβ42 monomeric ensemble rather than an artifact of any single set of simulation conditions.

**Figure 5.**
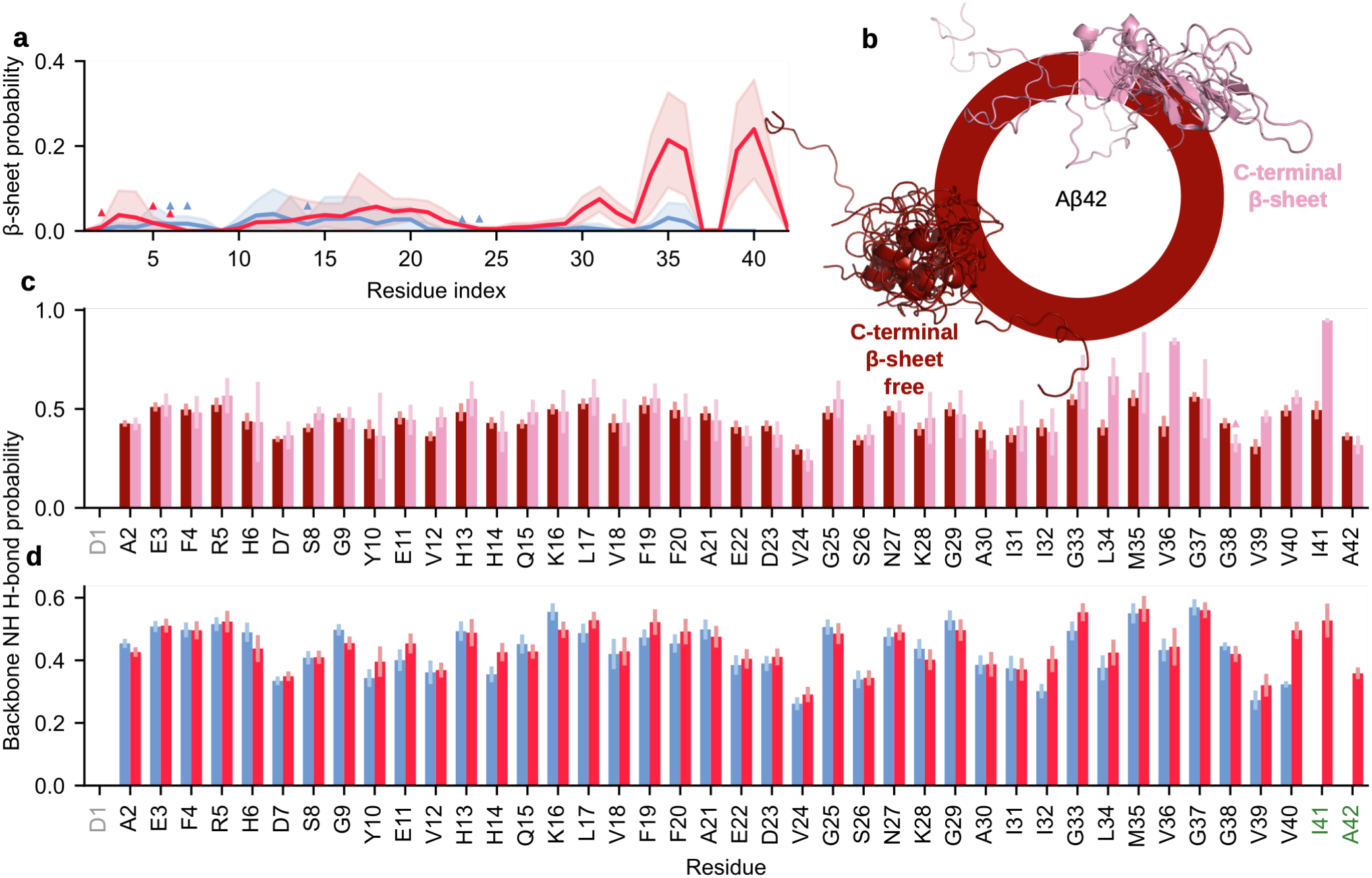
Transient C-terminal β-sheet formation in Aβ42 produces subtle local changes in backbone hydrogen bonding without detectable isoform-level differences. **(a)** Residue-resolved β-sheet propensity comparing Aβ40 (blue) and Aβ42 (red), showing enhanced β-structure formation in the C-terminal region of Aβ42 (residues ∼32–42). **(b)** Weighted populations of Aβ42 conformations containing a C-terminal β-sheet (pink; 7.2 ± 5.1%) and the corresponding C-terminal β-sheet–free ensemble (dark red). **(c)** Per-residue backbone NH hydrogen-bond occupancy for Aβ42 conformations classified as C-terminal β-sheet–free (dark red, see text) or C-terminal β-sheet–containing (light pink). **(d)** Per-residue backbone NH hydrogen-bond occupancy comparing Aβ40 and Aβ42, showing minimal isoform-dependent differences within error across the sequence. In (a), (c), and (d), shaded regions and errors are the extrapolated plateau of the blocking curve (see **SI**). Residues marked ▴ are those for which the extrapolated plateau exceeded three times the fitted error at the longest block, and for these the error shown is the fitted error at one replica and is a lower bound. In (c) and (d), residue labels in grey mark positions with no data (D1) and labels in green mark residues present only in Aβ42 (I41, A42).

To examine whether these transient β-structures are associated with changes in backbone hydrogen bonding, the Aβ42 ensemble was partitioned into conformations containing C-terminal β-sheet structure and all remaining frames (Figure 5b). The β-sheet–containing sub-ensemble, defined by requiring residues 34–36 and 39–41 to adopt β-sheet structure with at least one reciprocal backbone hydrogen bond within the motif (see SI), accounts for 7.2 ± 5.1% of the reweighted Aβ42 ensemble (weighted population ± blocking standard error). The complement, labeled C-terminal β-sheet–free in Figure 5, is defined by failure to meet this criterion and therefore includes frames with partial C-terminal β-structure. Comparison of these two sub-ensembles revealed differences in per-residue backbone NH hydrogen-bond occupancy, which were most apparent in the C-terminal region (Figure 5c). The largest differences occurred at V36 and I41, where backbone NH hydrogen-bond occupancy was higher in motif-containing frames. Outside the C-terminal region, the two sub-ensembles showed broadly similar occupancy profiles.

Importantly, direct comparison of backbone NH hydrogen-bond occupancies between Aβ40 and Aβ42 showed no systematic isoform-dependent differences across the sequence (Figure 5d). Thus, the hydrogen-bonding differences associated with transient C-terminal β-sheet formation in Aβ42 do not propagate into large differences at the level of ensemble-averaged isoform comparison, consistent with the low population of these conformers.

The β-structures captured in the metadynamics simulations represent low-population conformational states identified from the reweighted ensemble. Their physical lifetimes cannot be determined from reweighted ensemble. By contrast, the CLEANEX experiments here report on ensemble-averages on the millisecond–second timescale. In the rare conformers observed in the simulations, β-sheet propensity occurs in one region where the CLEANEX measurements differ between Aβ40 and Aβ42. Because *k*_app_ integrates contributions from hydration, backbone geometry and side-chain dynamics, a change in *k*_app_ does not identify which of these contributions differs. sPRE measurements provide an orthogonal but semiquantitative readout of solvent exposure and, under our low-concentration conditions, are limited by signal-to-noise and aggregation. Consequently, low-population β-conformers could be invisible to sPRE if they do not substantially alter the PRE slope. The sPRE slopes we observed show no isoform-specific pattern corresponding to the CLEANEX difference. Taken together, the two NMR measurements do not establish a difference in solvent exposure between the isoforms. The β-structures observed in the simulations may nonetheless be aggregation-relevant, by seeding intermolecular contacts once oligomerization begins. A mechanism that depends on rare conformational excursions and encounter complexes does not require a difference in average monomer solvation.

Our observations are consistent with previous work, including NMR analyses by Bax and colleagues, who showed that Aβ42 populates C-terminal β-structure more frequently than Aβ40. In those studies, urea-denaturation NMR revealed a lowly populated, transient β-hairpin at the C-terminus of Aβ42 that is less prevalent and structurally distinct in Aβ40.^3^ The agreement of our simulations and these independent findings supports the idea that the two additional residues in Aβ42 bias the conformational ensemble toward transient C-terminal β-conformations. Although such states are rare within the monomeric ensemble, they may represent aggregation-prone substates, even as the dominant monomeric solvation and disorder profiles remain highly similar between the two isoforms.

A particular caveat of our experimental comparison is that it is restricted to the shared 1–40 sequence, since I41 and A42 are not present in Aβ40. The two additional C-terminal residues can be measured in Aβ42 but not compared between isoforms, and their role is assessed here by simulation. Residues 32–42 display the highest β-sheet propensity observed in either isoform (Figure 5a), with I41 contributing prominently to the transient C-terminal β-structure that is absent in Aβ40. These findings suggest that the two additional C-terminal residues in Aβ42 may promote aggregation-relevant conformational substates and/or hydrophobic intermolecular interactions without measurably perturbing the average solvation properties of the shared 1–40 region.

## Conclusions

Our combined NMR and simulation analyses demonstrate that the monomeric ensembles of Aβ40 and Aβ42 share similar solvation properties. CLEANEX-PM experiments, controlled for pH and aggregation artifacts, revealed apparent exchange rates across residues 1–31 that are indistinguishable between the isoforms at the resolution of these measurements. The Aβ42/Aβ40 apparent-rate ratio was about 20% lower at the six measured C-terminal sites than at the measured sites in residues 1–31. An earlier study first addressed this question by CLEANEX-PM,^30^ reporting reduced water–amide transfer in Aβ42 relative to Aβ40 at most sites along the sequence. There, the isoform comparison was a supporting observation within a study directed at a peptide inhibitor of aggregation, and the measurements predate several methodological developments applied here. We note that the reported differences were largely uniform in sign along the chain, including within the N-terminal region where the two isoforms show indistinguishable chemical shifts,^2^ and that the largest deviations did not coincide with the C-terminal region in which isoform-specific structure has subsequently been established by denaturant-dependent NMR^3^ and by simulation.^9^ Both a modest pH offset between independently prepared samples and differential monomer depletion during sequential acquisition would be expected to reduce apparent exchange across the whole sequence for the faster-aggregating isoform. The measures adopted here, careful pH checks, pseudo-3D acquisition, five independent preparations per isoform, and explicit quantification of monomer depletion over the course of each experiment, were designed to address these specific confounders, and under these conditions we only see a modest change at the C-terminus. Our solvent PRE measurements showed no isoform-specific deviations in surface accessibility, supporting the view that both peptides are similarly solvent-exposed in their monomeric states.

All-atom explicit solvent metadynamics simulations corroborated this conclusion: global ensemble descriptors, residue-level SASA, and backbone hydrogen-bond occupancies were nearly identical between isoforms, with only subtle and non-systematic residue-specific variations. Importantly, no consistent solvation differences emerged that could plausibly account for the higher aggregation propensity of Aβ42.

A subtle but clear distinction arose in secondary structure propensities. Our simulations indicated a modest but consistent enrichment of transient β-strand conformations in the C-terminal region of Aβ42, a feature absent in Aβ40. These rare conformers coincide with the one region where the CLEANEX measurements differ between isoforms: the isoform ratio at residues 32–39 is about 20% lower than in residues 1–31. sPRE measurements show no corresponding signature, but the uncertainties between the two NMR measurements are not comparable: the CLEANEX intervals resample whole preparations, while the sPRE interval does not include sample-to-sample variation. The regional difference observed by CLEANEX is nonetheless consistent with previous NMR ensemble studies reporting more frequent C-terminal β-structure in Aβ42.^3^ A slower-exchanging C terminus in Aβ42 has since been reported independently by millisecond HDX-MS, although at peptide resolution and relative to the rest of the chain rather than to Aβ40.^20^

Together, these findings provide no evidence that differences in aggregation between Aβ40 and Aβ42 can be attributed to differences in ensemble-averaged solvation within the shared 1–40 region of the monomer. Instead, the mechanistic origin of enhanced Aβ42 aggregation may lie in structural or thermodynamic features associated with the two additional C-terminal residues that are not captured by ensemble-averaged solvent accessibility measurements under the conditions used here. These effects may arise from rare monomeric conformations and/or from the additional hydrophobic surface contributed by the two additional C-terminal residues. Furthermore, such effects may emerge or become amplified during early intermolecular association, where the C-terminal extension of Aβ42 first participates in encounter complexes and early oligomeric interfaces. Consistent with this, single-molecule measurements find that Aβ42 dimerizes more readily than Aβ40 (*K*_d_ value of 16 vs 53 mM) through heterogeneous, largely nonspecific interactions,^21^ indicating that an isoform difference emerges on assembly rather than in the monomeric ensemble alone.

## Methods

### NMR sample preparation

^15^N uniformly labeled Aβ40 and Aβ42 were purchased from rPeptide. Lyophilized peptide samples were dissolved in 1% NH_4_OH on ice at 1 mg/ml solution, following the supplier’s instructions. NMR samples containing 20 µM ^15^N-labeled Aβ40 or Aβ42 were prepared in phosphate-buffered saline (PBS; Oxoid Phosphate Buffered Saline Tablets, Dulbecco A) supplemented with 20 µM ^13^C, ^15^N histidine and 2% (v/v) DMSO-d_6_. Concentrated stocks were pH-matched on ice to within ±0.03 units using a microtip pH meter before dilution. Histidine was included as an internal reporter of sample quality.

### NMR experiments

All NMR experiments were recorded at 278 K in new quartz tubes (Norell) to minimize protein aggregation. NMR data were processed using NMRPipe^31^ and Sparky.^32^ Pseudo-3D CLEANEX-PM-FHSQC experiments were recorded on a 700 MHz Bruker Avance III spectrometer equipped with a TCI cryogenic probe, using 20 µM ^15^N-labeled Aβ as described above. In this scheme all mixing delays are acquired within each increment of the indirect ¹⁵N dimension, so every delay samples the same average monomer concentration over the acquisition. Mixing times (*τ*_m_) were distributed between 5 - 250 ms, with five randomized mixing times per preparation. 64 scans and an FID size of 1024 × 128 (complex points) were used. Experiments were performed on five independent preparations of each isoform. An F-HSQC experiment was recorded as a reference immediately before the CLEANEX pseudo-3D cube for every preparation (ref1), and immediately after it (ref2) for three of the five preparations for each isoform. 1D ^1^H, 1D ^13^C-edited spectra were recorded before and after the cube to assess sample quality.

For sPRE experiments, 10 mM gadodiamide stock was prepared in water and added to concentrated ^15^N-labeled Aβ samples, diluting the protein to a final concentration of 20 µM. Final concentrations of gadodiamide were 0, 1, 2 and 4 mM. Peptide, buffer and DMSO were supplied from concentrated stocks and made up to a constant final volume with the aqueous gadodiamide stock and water, so that final buffer and DMSO concentrations were matched across the series and only the gadodiamide concentration varied. Each gadodiamide concentration was measured on an independently prepared sample, four per isoform. Signal intensity was measured in a series of ^15^N-^1^H HSQC experiments, with 1D ^1^H and 1D ^13^C-edited spectra recorded before and after the analysis.

Peak intensities were normalized to a reference intensity on a per-residue basis. Where a post-acquisition reference was available, the geometric mean of the two references, 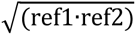, was used over the arithmetic mean, as a fixed fraction of the remaining monomer is lost per unit time rather than a fixed amount. The pre-acquisition reference alone was used for the remaining preparations. Two alternative schemes, normalizing all preparations to the pre-acquisition reference and restricting the analysis to preparations with both references, are reported as a sensitivity analysis (Figure S4).

Normalized intensities were fitted to Equation 1, where *I* is peak intensity, *I*_0_ is reference peak intensity, *k*_app_ is apparent exchange rate, and *R*_protein_ and *R*_water_ are effective relaxation rates reflecting the evolution of magnetization during the CLEANEX experiment, and therefore representing combinations of longitudinal and transverse relaxation contributions for the protein and water, respectively. *R*_water_ was held constant at 0.6 s^-1^.^15^

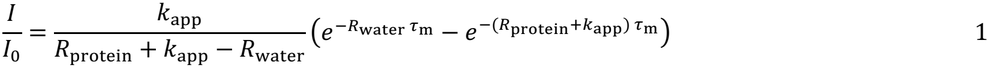

Fitting was carried out by nonlinear least squares analysis with *k*_app_ and *R*_protein_ each free and bounded to 0–50 s⁻¹. For each residue, data from all preparations were pooled into a single fit, and the fitted *k*_app_ is reported as an apparent exchange rate. V40 was excluded from isoform comparisons because its amide is C-terminal in Aβ40 but internal in Aβ42; I41 and A42 have no Aβ40 counterpart. Rates were obtained for 25 residues in Aβ40 and 23 in Aβ42, and the 21 residues common to both were compared.

Isoform ratios *k*_app_ (Aβ42)/*k*_app_(Aβ40) were summarized as geometric means, equivalent to the arithmetic mean of *ln*(isoform ratio). Two windows were used, residues 1–31 and residues 32 and above, a boundary defined by the published β-hairpin register (I32–A42).^3^ The step is the ratio of the two window means.

Uncertainties were estimated by a cluster bootstrap over preparations. In each of 1,000 replicates, five preparations were drawn with replacement, independently for each isoform; every residue was refitted on the pooled resample; and the window means and step were recomputed. Reported 95% confidence intervals are the 2.5th and 97.5th percentiles of the resulting distributions; point estimates are from a single fit to all preparations.

Ten leave-one-out estimates were obtained by dropping each preparation of each isoform in turn. The C-terminal step was assessed by an exact permutation test over residues, in which the observed step was compared against the distribution obtained by assigning six of the 21 residues to the C-terminal window across all 54,264 possible partitions. The reported p-value is the fraction of partitions giving a step at least as extreme as that observed.

Monomer depletion was quantified as follows: For the three preparations of each isoform with both references, per-residue signal retention was calculated as the ratio of post- to pre-acquisition intensities. Dependence on sequence position was assessed by linear regression of retention against residue number and by comparing the N- and C-terminal halves of the chain.

In sPRE experiments, for each residue, amide signal intensities at 0, 1, 2 and 4 mM gadodiamide were normalized to the intensity of the same residue at 0 mM. A straight line was fitted to the normalized intensities against gadodiamide concentration by linear regression, and the fitted gradient is reported as the sPRE slope. Uncertainties are the standard errors on the fitted gradients. Residues for which fewer than two concentrations were quantifiable were excluded, as were residues whose fitted gradient was indistinguishable from zero.

### All-atom metadynamics simulations

To generate conformational ensembles of monomeric Aβ40 and Aβ42, all-atom explicit solvent molecular dynamics (MD) simulations of these peptides were performed using GROMACS (version 2022.5)^33^ patched with the PLUMED library (version 2.9.0).^34^ The CHARMM22* force field^27^ along with the TIP3P water model,^28^ was used to model atomic interactions as it agrees well with experimental data for Aβ40 and Aβ42.^6–8^

To obtain a starting conformation, Aβ40 was initially modeled as a linear peptide using PyMol^35^ and subsequently solvated, energy minimized, equilibrated in the NVT and NPT ensembles at 278 K, and finally simulated in the NVT ensemble at 600 K. A collapsed structure of Aβ42 was taken from a previous study.^7^ The topology and coordinate files for both peptides were created using the “heavyh” flag in GROMACS for hydrogen mass repartitioning.^36^ The collapsed peptides were solvated in rhombic dodecahedron boxes with initial volumes of 353.625 nm³ and 368.23 nm³ with 11,376 and 11,734 water molecules, respectively. Na^+^, K^+^, and Cl^-^ ions were also added to match NaCl and KCl experimental buffer concentrations of 0.137 M and 0.00268 M respectively. Charges of ionizable residues were set based on a pH of 8.0. The solvated peptides were energy minimized using the Steepest Descent algorithm with a maximum force parameter of 1000 kJ mol^-1^ nm^-1^ and subsequently simulated at 600 K in the NVT ensemble, from which 100 structurally diverse conformations were selected based on pairwise Root Mean Square Deviation (RMSD) analysis and used to initialize independent production replicas.

The replicas were equilibrated in the NVT ensemble at 278 K for 1 ns using the v-rescale thermostat^37^ and in the isothermal-isobaric NPT ensemble at 278 K with a reference pressure of 1 bar for 1 and 2 ns respectively for Aβ40 and Aβ42, using the c-rescale barostat.^38^ Position restraints were not applied during equilibration. Subsequently, production simulations were executed in the NPT ensemble at 278 K and a target pressure of 1 bar using the v-rescale thermostat and the Parrinello-Rahman barostat.^39^ A timestep of 4 femtoseconds was used based on hydrogen mass repartitioning.^36^ LINCS constraints were applied to bonds involving hydrogen,^40^ a cutoff of 1.2 nm was used for Coulombic and Van der Waals interactions, and electrostatic interactions were modeled using the Particle-Mesh Ewald method.^41^

To enhance conformational sampling, the 100 replicas for each Aβ variant were simulated using well-tempered parallel bias metadynamics^25,26^ with a gaussian deposition pace of 2 ps, an initial height of 1.2 kJ mol^-1^, and a bias factor of 24. The same set of six collective variables (CVs) was used for both peptides, namely the α-helical content, the β-sheet content, the radius of gyration, the correlation between dihedral angles, the number of hydrophobic contacts, and the amount of salt bridges as previously described.^7^ The Aβ40 and Aβ42 simulations were run for a replica-accumulated time of 30.68 and 30.98 µs, respectively. Convergence and statistical uncertainty were assessed by blocking analysis (see SI and Figure S8).

## Supplementary information

Supplementary information includes several figures and methods. Code that supports the findings of this study is available from GitHub at https://github.com/XDT-UCL/amyloid_beta_40v42_nmr_md. All data files are available from Zenodo at https://doi.org/10.5281/zenodo.21649358. PLUMED input files required to reproduce the metadynamics simulations results reported in this paper are available on PLUMED-NEST (www.plumed-nest.org), the public repository of the PLUMED consortium,^34^ as plumID:26.022.

## Acknowledgements

The authors acknowledge Angelo Figueiredo, Jasmine Cornish, Pietro Sormanni, Francesco A. Aprile, Concetta Cozza, and Alfonso De Simone for helpful discussion. GTH was supported by the Churchill Scholarship, Gates-Cambridge Fellowship, Rosalind Franklin Research Fellowship at Newnham College, Schmidt Science Fellowship, and a BBSRC Discovery Fellowship (BB/X009955/1). KS was supported by the University College London-Birkbeck Medical Research Council Doctoral Training Programme (MR/W006774/1) and UCL Division of Biosciences funding. AR was supported by the Biochemical Society Summer Vacation Studentship and the UCL Faculty of Life Sciences Alumni Studentship. DFH is supported by the UKRI and EPSRC (EP/X036782/1). The BBSRC (BB/R000255/1), Wellcome Trust (ref101569/z/13/z), and the EPSRC are acknowledged for supporting the NMR facility at University College London. Bind Research is supported by the UK Government via the Department for Science, Innovation and Technology’s Research Ventures Catalyst Programme, Eric and Wendy Schmidt, and the Klaff Family Foundation. We also thank the operations team at Bind Research: Melissa Strange, Wendy Bushell, Laura Fletcher, Amanda Rogers, Sharna-Kay Daley, Alex Messam, and Stephanie Pritchard. The authors acknowledge the use of the UCL Kathleen High Performance Computing Facility (Kathleen@UCL), and associated support services, in the completion of this work. Claude (Anthropic) and ChatGPT (OpenAI) were used to develop, refine, and debug analysis code, to assist with statistical analysis, and to edit and refine the text of the manuscript. All outputs were reviewed and verified by the authors, who take full responsibility for the content of this work. This paper was typeset with the bioRxiv word template by @Chrelli: www.github.com/chrelli/bioRxiv-word-template.

## Author contributions

GTH, MV, and DFH designed the study. KS, DFH, and GTH performed NMR experiments. KS, GTH, and DFH analyzed NMR data. AR, GTH, TL, CC, and MB performed and analyzed the dynamics simulations. MV, DFH, and GTH obtained funding. All authors discussed the results and commented on the paper.

