## Supplementary material for "Monomeric Aβ40 and Aβ42 share similar solvation profiles but differ subtly in C-terminal structural propensity": SI

bioRxiv

[a] Department of Structural and Molecular Biology, Division of Biosciences, University College London, London WC1E 6BT, UK
[b] Bind Research, Apex, 1 Tribeca Walk, London, NW1 0QE, UK
[c] Centre for Misfolding Diseases, Yusuf Hamied Department of Chemistry, Lensfield Road, Cambridge CB2 1EW, UK
[d] Current address: Department of Biosciences, University of Milano, Milano, Italy
[e] Current address: Institut Pasteur, Université Paris Cité, CNRS UMR 3528, Computational Structural Biology Unit, Paris, France
[f] The Francis Crick Institute, London, NW1 1AT, UK
[†] These authors contributed equally to this work.
*Correspondence should be addressed to G.T.H. (g.heller@ucl.ac.uk)


### Further Materials and Methods

#### Collective variables used in metadynamics simulations

To enhance sampling, the following six collective variables (CVs) were employed as described below.[1] The width of the Gaussians deposited for each peptide was determined by the standard deviation of the variable in the 1 ns simulations in the NPT ensemble performed for equilibration.

1. α -helix content (helix)

   A CV to quantify the α-helical content of the Aβ40 and Aβ42 peptides was defined in PLUMED[2] using the `ALPHARMSD` keyword. This is calculated by taking all possible six-residue fragments of the peptide and calculating the distance root mean squared deviation ($D_{\mathrm{RMSD}}$) between each of the fragments and an ideal α-helical configuration for those fragments. The $D_{\mathrm{RMSD}}$ involves calculating the RMSD between all interatomic distances within the fragment and the ideal α-helical conformation for that segment. The values of $D_{\mathrm{RMSD}}$ for each segment are then combined to give an overall score for the helical content using the following switching function:

   $$s_{\alpha-\mathrm{helix}} = \sum_i \frac{1 - \left(\frac{D_{\mathrm{RMSD}_i}}{D_{\mathrm{RMSD}_0}}\right)^8}{1 - \left(\frac{D_{\mathrm{RMSD}_i}}{D_{\mathrm{RMSD}_0}}\right)^{12}}, \tag{S1}$$

   where $D_{\mathrm{RMSD}_i}$ is the $D_{\mathrm{RMSD}}$ for the $i$-th fragment in the peptide, and $D_{\mathrm{RMSD}_0}$ is 0.08 nm. Gaussian widths of 0.87 and 0.64 were used for Aβ40 and Aβ42 simulations, respectively.

2. β-sheet content (beta)

   A CV to probe the total β-sheet content was defined using the `PARABETARMSD` and `ANTIBETARMSD` keywords in PLUMED, which quantify the parallel and anti-parallel β-sheet content, respectively, within a polypeptide chain. The calculation defines all possible six-residue segments in the peptide, each comprising two sets of contiguous three-residue segments separated by three or more residues. For each six-residue segment, the $D_{\mathrm{RMSD}}$ between the segment and an ideal parallel or anti-parallel β-sheet segment is calculated, and the values are combined to give overall scores for total parallel and anti-parallel β-sheet content, $s_{\mathrm{parallel}}$ and $s_{\mathrm{anti-parallel}}$, using **Equation S1**. The final CV was calculated as $s_{\mathrm{parallel}} + s_{\mathrm{anti-parallel}}$. Gaussian widths of 0.27 and 0.41 were used for Aβ40 and Aβ42 simulations, respectively.

3. Radius of gyration (rgyr)

   The radius of gyration CV was defined using the `GYRATION` key word in PLUMED defined as:

$$s_{\text{gyr}} = \left( \frac{\sum_{i=1}^{n} m_i |r_i - r_{\text{COM}}|^2}{\sum_{i=1}^{n} m_i} \right)^{\frac{1}{2}} \tag{S2}$$

and

$$r_{\text{COM}} = \frac{\sum_{i=1}^{n} m_i r}{\sum_{i=1}^{n} m_i}, \tag{S3}$$

where $r_i$ and $m_i$ are the position and mass of atom $i$ and $r_{\text{COM}}$ is the center of mass, calculated using $C_\alpha$ atoms. Gaussian widths of 0.12 were used for this CV for both Aβ40 and Aβ42.

4. Number of hydrophobic contacts (hydro)

   To explore conformations with varying degrees of hydrophobic interactions, a CV to quantify the number of intra-peptide hydrophobic contacts was defined. This was calculated as the number of $C_\beta$ atom contacts between alanine, valine, leucine, isoleucine, methionine, phenylalanine, proline, and tryptophan residues. A contact was defined as an inter-atomic distance of 0.6 nm or less. The `COORDINATION` keyword in PLUMED was used to define this CV, where inter-atomic contacts were quantified as:

$$s_{\text{coord}} = \sum_{i \in A} \sum_{j \in B} \frac{1 - \left( \frac{d_{ij}}{d_0} \right)^6}{1 - \left( \frac{d_{ij}}{d_0} \right)^{12}}, \tag{S4}$$

   where $A$ and $B$ are separate groups of atoms. In this case, group $A$ is the same as group $B$, and self-contacts are discounted. $d_{ij}$ is the distance between residues $i$ and $j$, and $d_0$ is 0.6 nm. To increase simulation speed, a neighbor list was used to define neighboring atoms, which was updated every 20 steps of the simulation, and a maximum distance threshold of 1 nm was used to define neighbors. Gaussian widths of 0.9 and 1.22 were used for Aβ40 and Aβ42 simulations, respectively.

5. Number of salt bridges (salt)

   This CV was defined to quantify the number of contacts between charged residues. It was defined using **Equation S4** where group $A$ consists of heavy atoms from the $-COO^-$ group of aspartate and glutamate residues, and group $B$ consists of all the heavy atoms from the $-NH_3^+$ group in lysine residues and $-C(NH_2)_2^+$ group in arginine residues. Gaussian widths of 5.02 and 7.37 were used for Aβ40 and Aβ42 simulations, respectively.

6. Dihedral angle correlation (dihcor)

   This CV was defined to calculate the sum of the correlation between all consecutive psi angles within the peptides using the `DIHCOR` keyword in PLUMED. The CV is calculated as:

$$s_{\text{tors}} = \frac{1}{2} \sum_{i} [1 + \cos(\psi_i - \psi_{i+1})] \tag{S5}$$

   Gaussian widths of 1.35 and 1.12 were used for Aβ40 and Aβ42 simulations, respectively.

Convergence of the CVs was assessed using a standard blocking analysis (see **Convergence analysis** and **Figure S8**).

### Details of structural ensemble analysis

The trajectories for monomeric Aβ40 and Aβ42 peptides consisted of 153,500 and 155,000 frames, respectively. All frames where the shortest distance between a peptide and its periodic image was 1.2 nm or less were discarded. This criterion removed 4,725 frames for Aβ40 and 5,453 frames for Aβ42, corresponding to 3.1% and 3.5% of the saved frames, respectively. After metadynamics reweighting, the excluded frames accounted for only 0.0015% (Aβ40) and 0.0021% (Aβ42) of the total statistical weights. To account for equilibration, the first 50% of the trajectories for each of the 100 replicas were discarded. The retained frames from all 100 replicas of each isoform were then pooled and treated as a single reweighted ensemble for subsequent analysis, yielding cumulative post-equilibration simulation times of about 14.78 and 15.01 μs for Aβ40 and Aβ42, respectively. For each isoform, the final shared bias potential $V_{\mathrm{PB}}$ was reconstructed from all Gaussians deposited by the 100 replicas. This fixed potential was then evaluated at $s_i$, the vector of collective-variable values for frame $i$, using `plumed driver`. Ensemble averages, probability densities, and residue-related observables were calculated using the normalized frame weights

$$w(s_i) = \frac{e^{\frac{V_{\mathrm{PB}}(s_i)}{k_{\mathrm{B}}T}}}{\sum_{j=1}^{N} e^{\frac{V_{\mathrm{PB}}(s_j)}{k_{\mathrm{B}}T}}} \tag{S6}$$

where $N$ is the total number of retained frames across all 100 replicas for that isoform, $k_{\mathrm{B}}$ is the Boltzmann constant, and $T$ is the temperature. Errors for weighted ensemble averaged observables were estimated from a blocking analysis[3] using a weighted block standard error,[4] with the blocking curve fitted by the two-exponential model[5] (**Equation S11**) and extrapolated to its plateau (**Equation S12**). Where the extrapolated plateau exceeded three times the fitted error at the longest block (one replica), the extrapolation was not trusted and the fitted error at the longest block was reported as a lower bound instead. These values are marked with a ▲ (**Figure 5**).

Contact maps were calculated based on Lennard-Jones and Coulombic interactions between residues. For each frame, the short-range (<1.2 nm) inter-residue Lennard-Jones and Coulombic interaction energies were calculated using the `gmx energy` command in GROMACS.[6] Each residue pair was then classified in every frame as −1 if its interaction energy fell more than one standard deviation below the mean, +1 if it fell more than one standard deviation above the mean, and 0 otherwise, where the mean and standard deviation were taken over all residue pairs and all frames weighted by the metadynamics weights. These per-frame classifications were then averaged over the reweighted ensemble. For display, the Lennard-Jones and Coulombic maps for a given isoform are combined into a single panel (**Figure 4b,c**), occupying the upper-right and lower-left triangles respectively, with the diagonal set to −1.

The hydrophobic, hydrophilic, and total solvent accessible surface areas (SASAs) for the peptides were calculated using the `gmx sasa` command in GROMACS[6] with hydrophobic atoms defined as those having a charge between -0.2 and +0.2 and the rest defined as hydrophilic. The relative hydrophobic and hydrophilic SASAs were calculated by dividing by the total SASA. Similarly, per-residue amide group SASAs were calculated as the backbone nitrogen and hydrogen atom SASA per residue.

To determine whether the backbone amide groups were involved in a hydrogen bond, the trajectories were simplified to retain only heavy protein atoms, backbone hydrogen atoms, and oxygen atoms in water molecules. The `mdtraj.wernet_nilsson` function[7,8] was then used to determine the atoms involved in hydrogen bonds per frame. A binary array was constructed per residue, with 1 used to define the existence of a hydrogen bond in a frame where the backbone amide group of that residue was the donor and an oxygen or nitrogen atom within the protein or water molecules was the acceptor.

β-sheet content was assigned using the `mdtraj.compute_dssp` function,[8,9] with residues counted as β-sheet where DSSP returned the extended-strand code E. Per-residue binary arrays encoding whether each residue was in a β-sheet per frame were used to calculate the reweighted probability of β-sheet formation at each residue. To isolate the conformations underlying the C-terminal β-sheet in Aβ42, frames in which all of residues 34, 35, 36, 39, 40, and 41 were assigned to a β-sheet were selected and then filtered to retain only those in which at least one of these six residues was reciprocally hydrogen bonded to another of the six, donating from its amide N–H to that residue's backbone carbonyl and accepting at its own carbonyl from that residue's amide N–H. This excludes frames in which the residues adopted β-sheet conformations paired with other parts of the chain. Per-residue hydrogen-bond occupancies and backbone amide group SASAs were compared between the retained C-terminal β-sheet frames and the remainder of the ensemble.

### Convergence analysis

Simulation convergence was assessed using a standard blocking analysis.[3] The first 50% of each of the 100 replica trajectories was discarded as equilibration. For each CV, the remaining frames of all replicas were pooled into a weighted, normalized histogram with 50 bins spanning the range of the CV, using reweighting factors derived from the metadynamics bias potential (see **Details of structural ensemble analysis**). Each replica was then divided into consecutive blocks of equal size, up to the full replica, such that no block spans two replicas. For every histogram bin and block size, the standard error of the bin probability, $\sigma$, was calculated as

$$\sigma = \sqrt{\frac{1}{N_{\mathrm{b}}(N_{\mathrm{b}} - 1)} \sum_i (u_i - u)^2} \tag{S7}$$

where $N_{\mathrm{b}}$ is the number of blocks, $u_i$ is the probability of the bin estimated from the $i$-th block, and $u$ is the probability of the bin over the entire post-equilibration trajectory.

To assess convergence of the free-energy surfaces, these standard errors were propagated to free-energy uncertainties. Because

$$F = -k_{\mathrm{B}}\, \mathrm{T} \ln u \tag{S8}$$

the uncertainty in the free energy of each bin is approximated by

$$\Delta F \approx k_B\, T\, \frac{\sigma}{u} \tag{S9}$$

with $T = 278$ K. For each block size, $\Delta F$ was computed for all bins that are non-zero in the pooled histogram and averaged to yield a single free energy uncertainty, $\langle \Delta F \rangle$. The uncertainty in $\langle \Delta \mathrm{F} \rangle$ was estimated as

$$\mathrm{error}(\langle \Delta \mathrm{F} \rangle) = \frac{\langle \Delta \mathrm{F} \rangle}{\sqrt{2(N_b - 1)}}. \tag{S10}$$

The free-energy uncertainty along each of the six collective variables rises with block size and does not reach a plateau within the accessible range, which is limited to one post-equilibration replica (**Figure S8**). The asymptotic value was therefore estimated by fitting each curve with the two-exponential block-error model:[5]

$$g(\tau_i, b) = \tau_i \left[ 1 - \frac{\tau_i}{b} \left( 1 - e^{-b/\tau_i} \right) \right], i = 1, 2$$

$$f(b) = A \sqrt{\frac{2}{n} [\alpha\, g(\tau_1, b) + (1 - \alpha)\, g(\tau_2, b)]} \tag{S11}$$

where $b$ is the block size, $n$ is the length of one post-equilibration replica, and $\tau_1$ and $\tau_2$ are the correlation times of a two-exponential model of the autocorrelation function, $C(t) = \alpha e^{-t/\tau_1} + (1 - \alpha) e^{-t/\tau_2}$, with $0 \leq \alpha \leq 1$, and $A$ is a scaling constant. All four parameters were determined from the fit.

As the block size increases, $f(b)$ rises to a limiting value, $f_\infty$:

$$f_\infty = A \sqrt{\frac{2}{n} [\alpha \tau_1 + (1 - \alpha) \tau_2]} \tag{S12}$$

where $\alpha \tau_1 + (1 - \alpha) \tau_2$ is the integrated correlation time.

For both isoforms, the fitted asymptotic uncertainties $f_\infty$ fall below $k_{\mathrm{B}}T$ at 278 K (2.3 kJ $mol^{-1}$; **Figure S8**), so free energies along all six collective variables are resolved to better than thermal energy.

Additional references are cited in the figure captions below.[10–17]

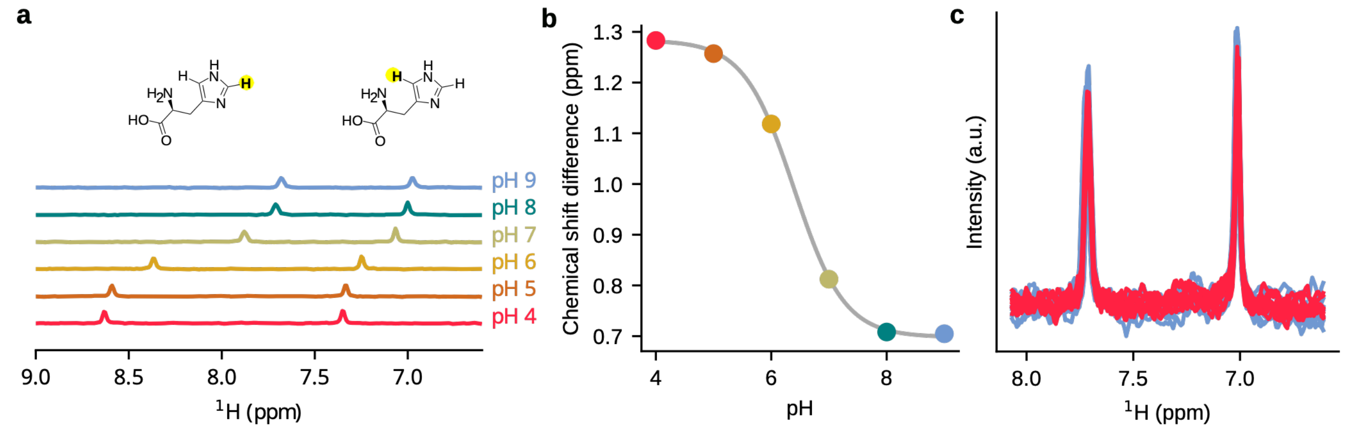


**Figure S1. $^{13}C$-labeled free histidine serves as an internal pH and sample-integrity reporter. (a)** Proton chemical shifts of the imidazole group vary systematically with pH. **(b)** A titration curve constructed from the chemical shift difference between the two imidazole proton resonances, which is insensitive to absolute referencing (fitted pK_a = 6.40 ± 0.02). The curve has largely flattened by pH 8.5, so at the pH used here matched shift differences constrain ΔpH only to approximately ±0.2 units. **(c)** Overlay of free histidine resonances from Aβ40 (blue) and Aβ42 (red) CLEANEX samples recorded before and after acquisition. The resonance positions are indistinguishable between isoforms, consistent with similar final-sample pH within the resolution of the histidine reporter, and the peaks remain sharp throughout, indicating that no retained preparation underwent gross aggregation during acquisition. Monomer depletion over the course of the acquisition is quantified separately in **Figure 1**.

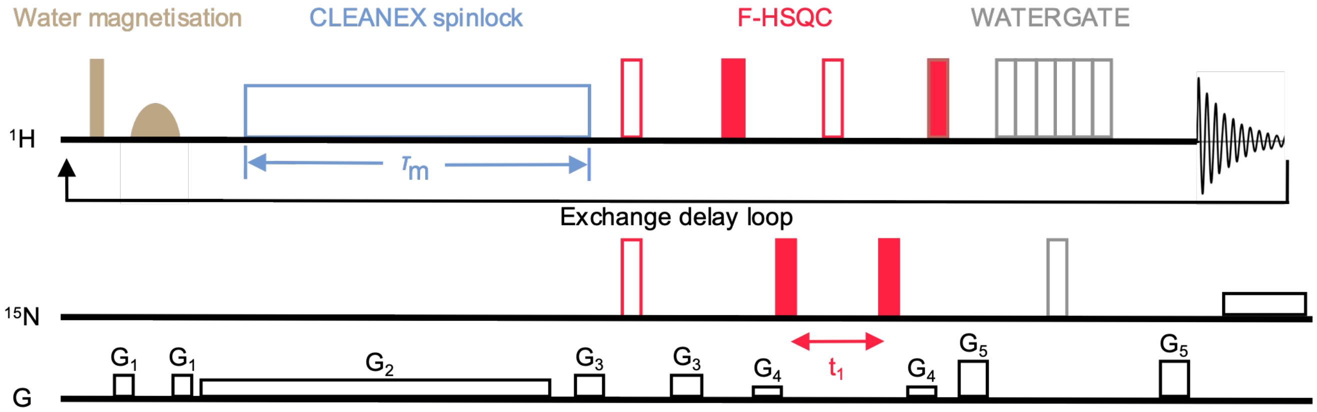


**Figure S2. Schematic of the pseudo-3D CLEANEX experiment.** In the conventional 2D CLEANEX-PM approach,[10,11] spectra at different exchange delays ($\tau_m$) are collected sequentially over several days, leading to systematic intensity loss as aggregation progresses. In the pseudo-3D implementation, the full set of exchange delays ($\tau_m$) is collected within each increment of the $^{15}N$ dimension, yielding a 3D NMR “cube.” This strategy averages aggregation-dependent signal loss across all delays and minimizes artifacts in the extracted exchange buildup curves.

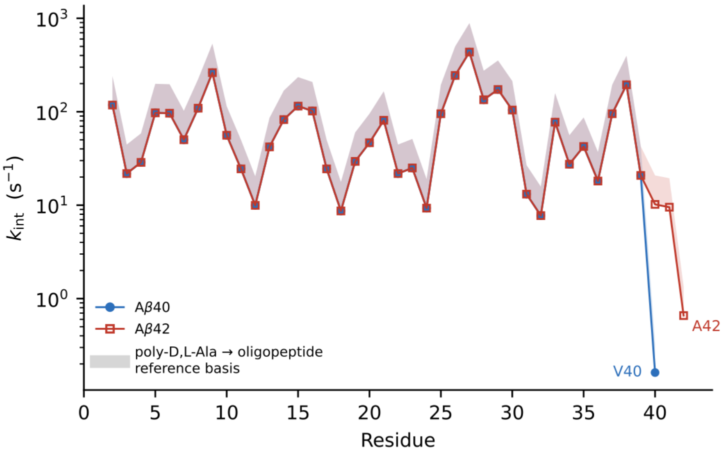


**Figure S3. Sequence-based predictions of intrinsic amide exchange are identical for Aβ40 and Aβ42 across residues 2–39.** Intrinsic exchange rates $k_{\mathrm{int}}$ calculated with SPHERE[12-14] for Aβ40 (blue circles) and Aβ42 (open red squares) under the experimental conditions ($H_2O$, pH 8.5, 5°C, free N- and C-termini). The two peptides are identical in sequence through residue 40 and sequence-based predictions depend only on neighboring residues, so the predicted rates coincide throughout this range. Aβ40 symbols lie beneath the open Aβ42 symbols. The isoforms diverge only at V40, whose amide is C-terminal in Aβ40 but internal in Aβ42, and at I41 and A42, which are absent from Aβ40. Rates are shown on the poly-D,L-alanine reference basis; shaded bands span the range to the alanine-in-oligopeptide basis. Both bases are shown because the appropriate reference peptide for disordered sequences is contested,[15,16] and a recent benchmark against millisecond HDX-MS of disordered proteins, including Aβ42, found that tripeptide-derived rates outperform poly-D,L-alanine.[17] Because the two bases differ by a uniform factor across all amides, the choice of basis shifts the absolute scale but not the comparison between isoforms.

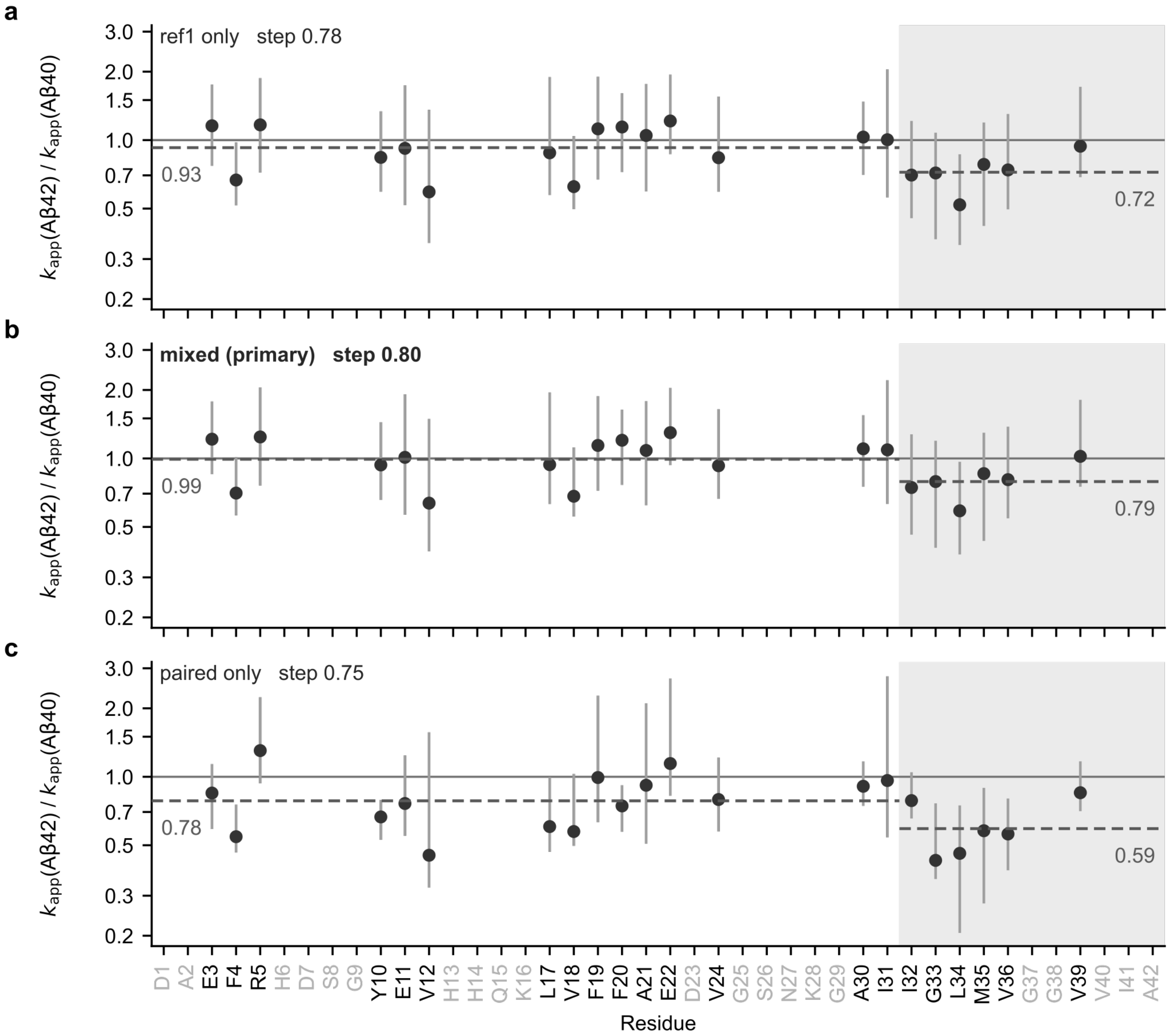


**Figure S4. CLEANEX-PM isoform ratios under three reference normalization schemes.** Ratio of apparent exchange rates, $k_{\text{app}}(\text{Aβ42})/\,k_{\text{app}}(\text{Aβ40})$, for the 21 residues quantified in both isoforms, under three normalization schemes: **(a)** every preparation divided by the pre-acquisition reference ($\text{ref1}$); **(b)** the scheme used in the main text, in which intensities are divided by the time-averaged reference $\sqrt{(\text{ref1}\cdot\text{ref2})}$ where a post-acquisition reference was available (three of five preparations per isoform) and by $\text{ref1}$ otherwise; **(c)** the three preparations per isoform for which both references were available, using $\sqrt{(\text{ref1}\cdot\text{ref2})}$ as a normalization factor. Points, error bars, dashed segment means, shading and exclusions are as in **Figure 2**. The mean over residues 1–31 varies across the three schemes (0.93, 0.99, 0.78), while the ratio between the two segment means does not (0.78, 0.80, 0.75).

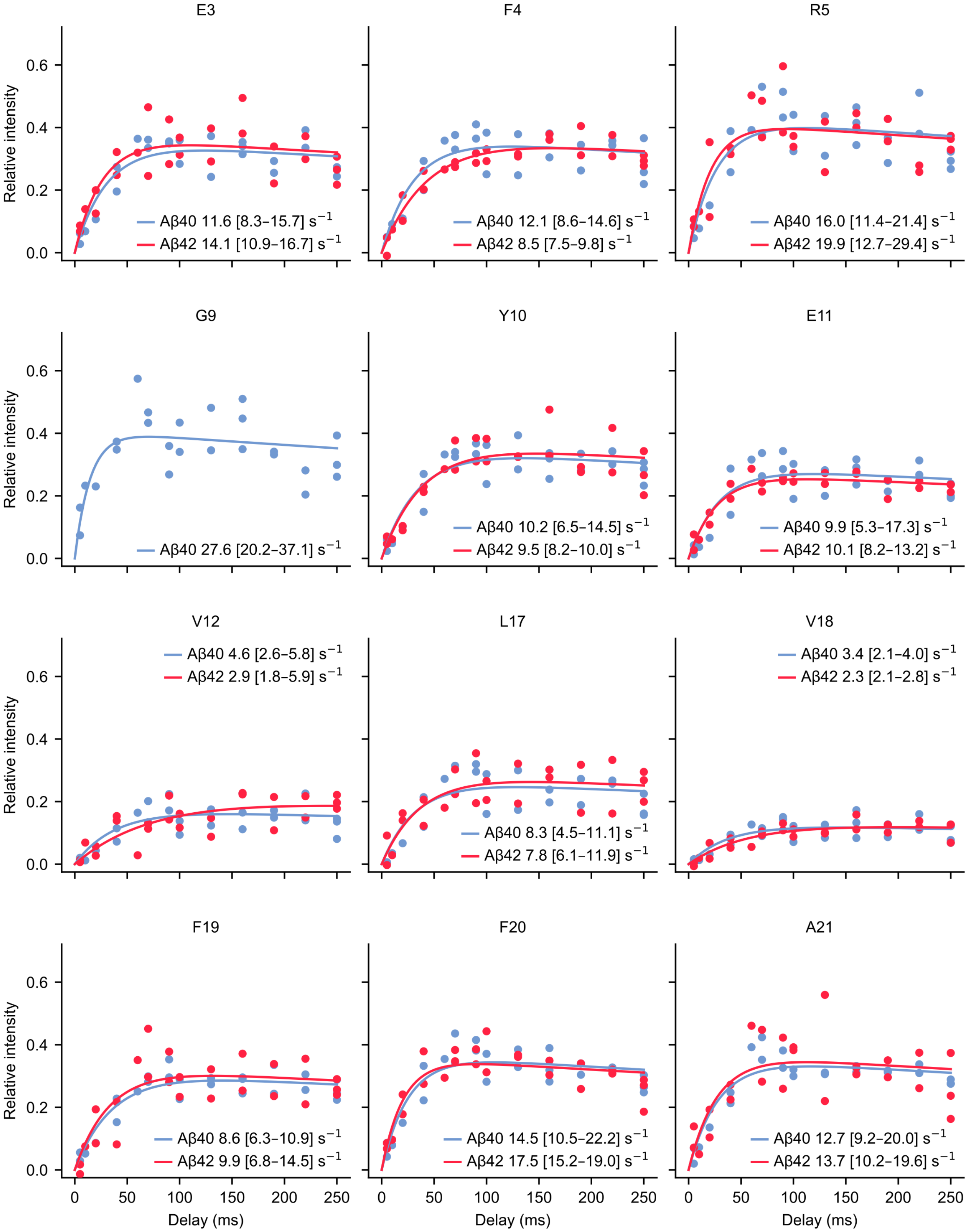


**Figure S5. Residue-resolved CLEANEX-PM buildup curves for Aβ40 and Aβ42 (N-terminal and central regions).** Normalized intensities are plotted against exchange delay ($\tau_m$) for residues in the N-terminal and central regions of Aβ40 (blue) and Aβ42 (red). Each preparation contributes one point per delay, and the delay sets differ between preparations. Solid lines are fits to the pooled data using the CLEANEX-PM exchange model (**Equation 1** of the main text). An isoform is shown only where the amide was quantifiable in all five of its preparations. Fitted rates are given as $k_{\text{app}}$ [95% confidence interval], from a bootstrap analysis resampling preparations.

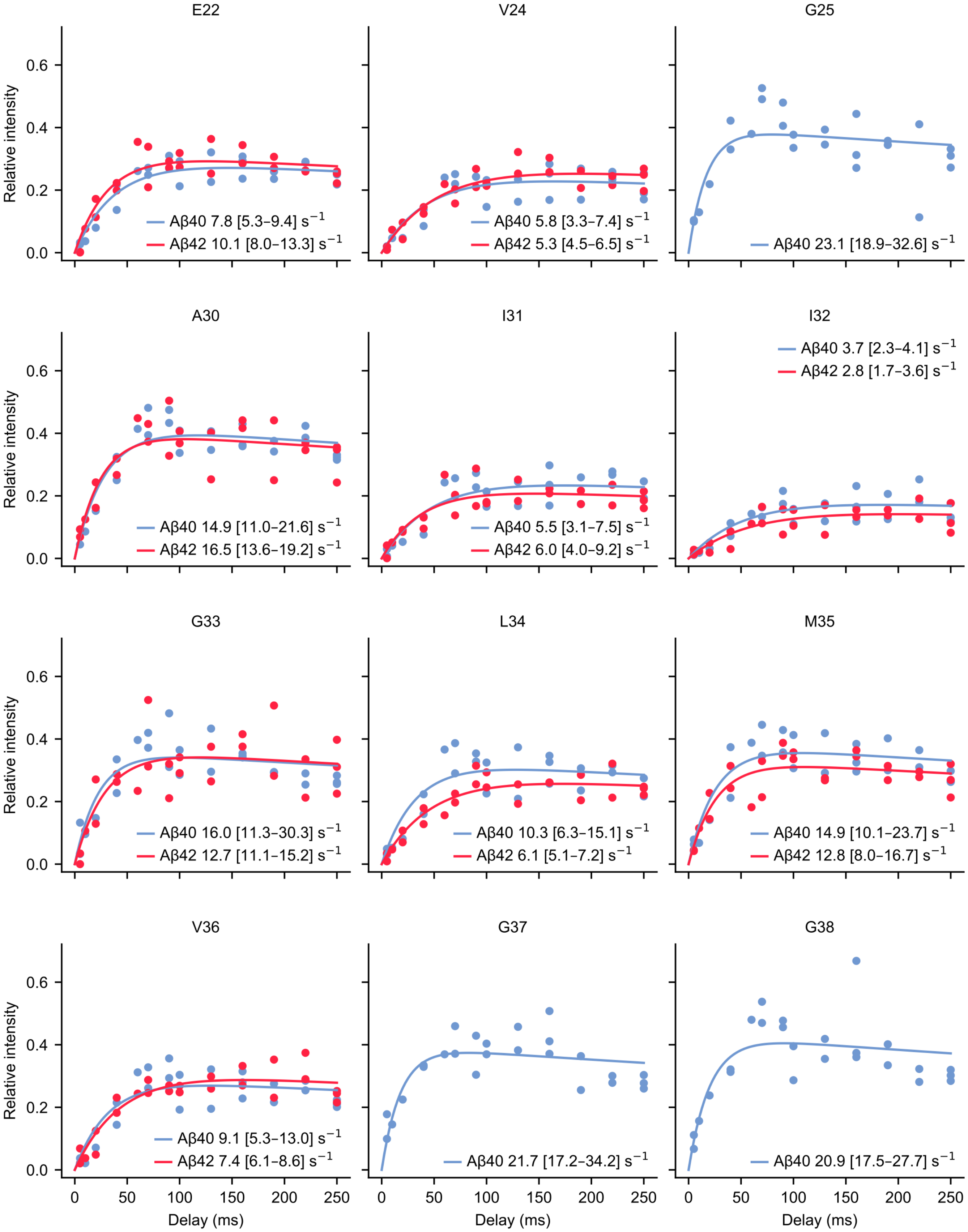


**Figure S6. Residue-resolved CLEANEX-PM buildup curves for Aβ40 and Aβ42 (central and C-terminal regions).** Normalized intensities are plotted against exchange delay ($\tau_m$) for residues in the central and C-terminal region of Aβ40 (blue) and Aβ42 (red). Each preparation contributes one point per delay, and the delay sets differ between preparations. Solid lines are fits to the pooled data using the CLEANEX-PM exchange model (**Equation 1** of the main text). An isoform is shown only where the amide was quantifiable in all five of its preparations. Fitted rates are given as $k_{\mathrm{app}}$ [95% confidence interval], from a bootstrap analysis resampling preparations.

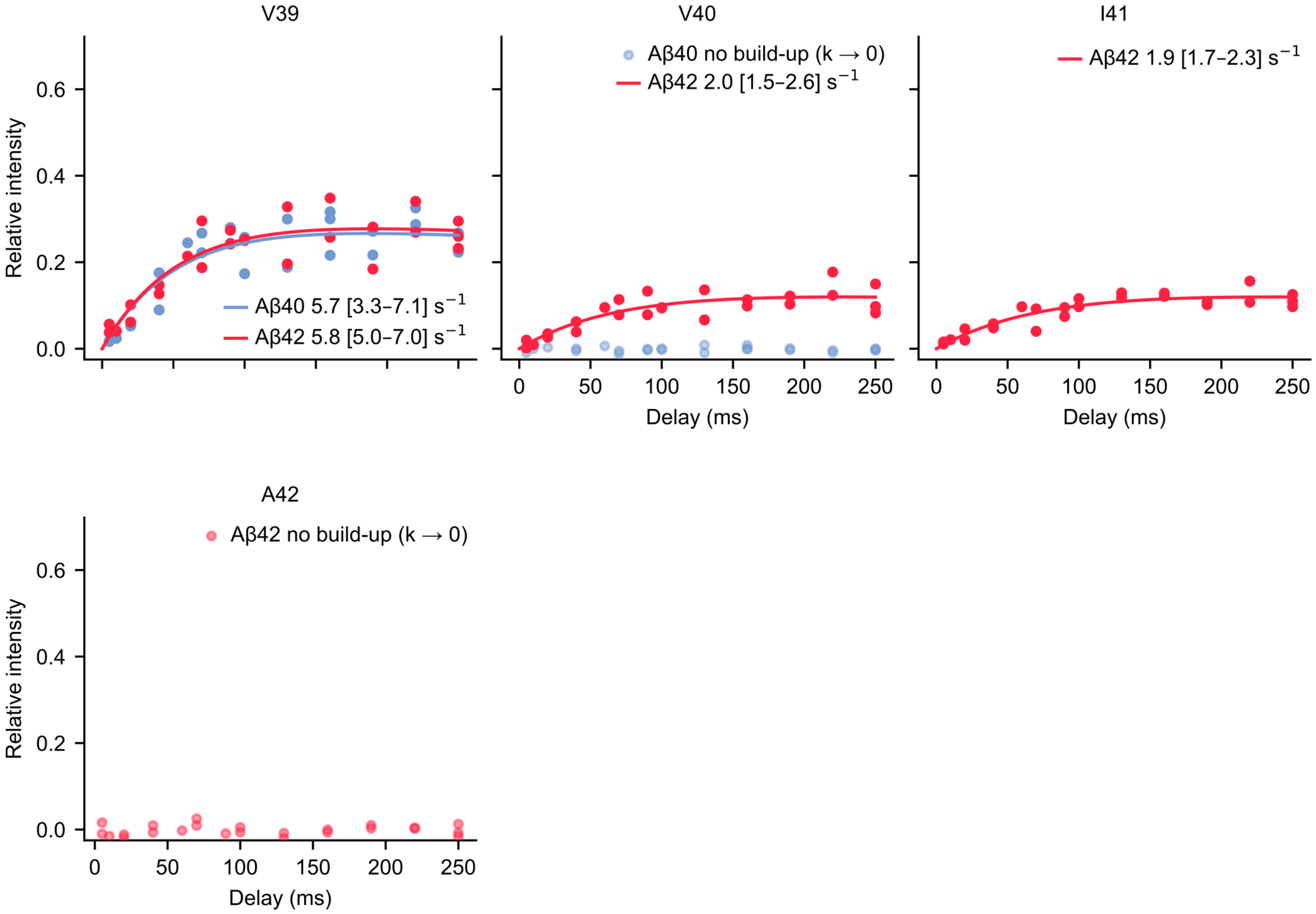


**Figure S7. Residue-resolved CLEANEX-PM buildup curves for Aβ40 and Aβ42 (extreme C terminus).** Normalized intensities are plotted against exchange delay ($\tau_m$) for residues at the extreme C-terminus of Aβ40 (blue) and Aβ42 (red). Each preparation contributes one point per delay, and the delay sets differ between preparations. Solid lines are fits to the pooled data using the CLEANEX-PM exchange model (**Equation 1** of the main text). An isoform is shown only where the amide was quantifiable in all five of its preparations. Fitted rates are given as $k_{\mathrm{app}}$ [95% confidence interval], from a bootstrap analysis resampling preparations. Where an amide was measured but gave no usable rate, its points are shown faded with no fitted line and labeled "no build-up (k → 0)": Aβ40 at V40, and Aβ42 at A42.

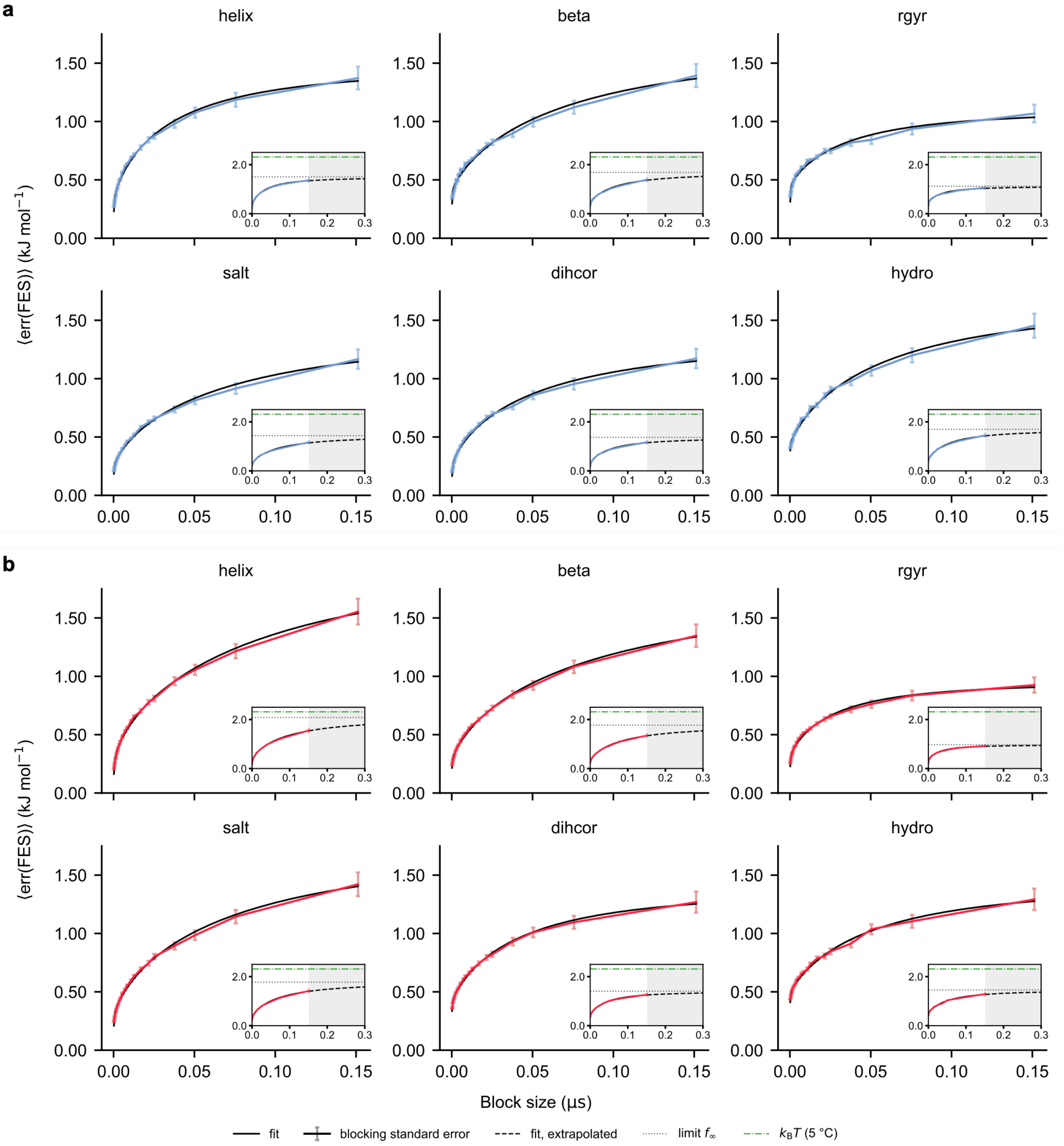


**Figure S8. Blocking analysis of the metadynamics free-energy surfaces for Aβ40 and Aβ42.** Block-averaged estimates of the free-energy surface (FES) error, $\langle \Delta F \rangle$ (**Equation S9**), as a function of block size, for each of the six collective variables: α-helical content (helix), β-sheet content (beta), radius of gyration (rgyr), number of salt bridges (salt), dihedral correlation (dihcor), and number of hydrophobic contacts (hydro), for **(a)** Aβ40 and **(b)** Aβ42. Error bars are the uncertainty on $\langle \Delta F \rangle$ (**Equation S10**). Blocks do not span replicas and the largest accessible block is one post-equilibration replica (~0.15 μs). Each curve is fitted with the two-exponential block-error model (**Equation S11**; black line).[5] Insets show the same fit extrapolated beyond the data (dashed line), with the shaded region marking block sizes longer than one replica where no data exist, together with its limiting value $f_\infty$ (dotted line; **Equation S12**) and $k_\mathrm{B}T$ at $278\ \mathrm{K}$ (green dash-dotted line). For all six collective variables in both isoforms, $f_\infty$ lies below $k_\mathrm{B}T$.
